# Carrier adjuvanticity, not receptor choice, limits receptor-directed mRNA-LNP tolerance in type 1 diabetes: a calibrated two-compartment model and one testable prediction

**DOI:** 10.64898/2026.11.30.770149

**Authors:** Ahmed Sabry, Mazen Sameh

## Abstract

Antigen-specific immunotherapy for type 1 diabetes has repeatedly failed to translate from the NOD mouse to human trials. Nucleoside-modified mRNA in lipid nanoparticles can induce antigen-specific regulatory T cells, but the ionizable lipid carries intrinsic IL-6-dependent adjuvanticity that can convert a tolerogenic signal into an immunogenic one.

We built a two-compartment ordinary differential model with eleven states: a pancreatic lymph node where the particle is taken up and T cells are primed, and an islet where beta cells are killed. The human module was calibrated by grid likelihood to the two TN-10 median times to diagnosis; PROTECT and BANDIT were not fitted and are compared only qualitatively. Every result is model output; no experiment was performed.

The fit reproduces both medians to within one month, the two fitted parameters trading off at *ρ* = 0.79. Separating the compartments removes most of a well-mixed model’s optimism: Week-30 beta-cell mass under anti-DEC-205 falls from 77.0% to 29.4%, and the carrier-adjuvanticity boundary from 25-38% to 20-30%. Two design sweeps show that absolute benefit falls steeply with entry beta-cell mass while relative benefit stays near 1.9-fold, and that a three-antigen cassette beats monotherapy only where per-antigen dose does not limit regulatory T-cell induction.

The model reduces to one measurable inequality: peak post-dose IL-6 below 1.55-fold baseline. A formulation that exceeds it and nevertheless tolerises would refute the model.

## 1. Introduction

Type 1 diabetes is an immunological paradox: rather than mounting a general assault on the exocrine pancreas, the adaptive immune system eliminates a single endocrine lineage, the insulin-secreting beta cell [1]. Why beta-cell precursors sit at the apex of autoimmune initiation, in mice and in humans, is a question about insulin biosynthesis, post-translational processing and secretory stress as much as about T-cell recognition [2].

Mature insulin is a 51-amino-acid hormone: a 21-residue A chain and a 30-residue B chain joined by two interchain disulfide bonds, with a third intrachain bridge inside the A chain. Beta cells do not make this heterodimer directly. Transcription at the INS locus (human chromosome 11) is followed by translation of preproinsulin on rough-endoplasmic-reticulum ribosomes, signal-peptide cleavage, chaperone-assisted oxidative folding of proinsulin, and Golgi-to-granule traffic; acidification of immature granules activates prohormone convertases PC1/3 and PC2 and carboxypeptidase E, which excise C-peptide and yield equimolar mature insulin and free C-peptide (Figure 1). Mice differ in a way that matters for tolerance: they carry two non-allelic insulin genes, Ins1 (islet-restricted) and Ins2 (islet and thymus), and this divergence shapes central deletion in the NOD mouse [2].

**Figure 1:**
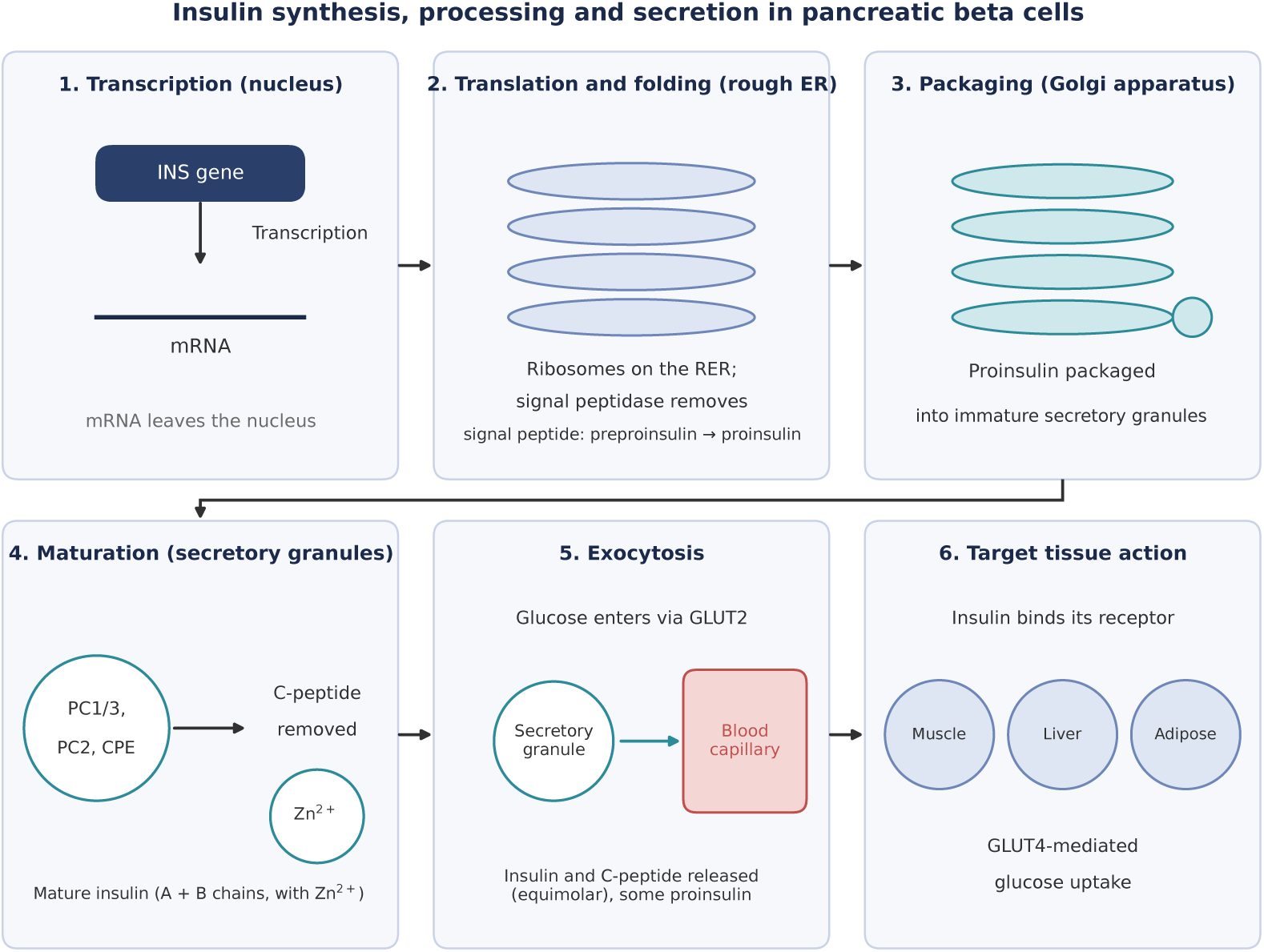
Insulin synthesis, processing and glucose-stimulated secretion in pancreatic beta cells (conceptual schematic, not model output; drawn in Python/Matplotlib). AI-assisted; see Section 2.11. Nuclear *INS* transcription (1); RER translation and signal-peptide cleavage of preproinsulin into folded proinsulin (2); Golgi packaging (3); proteolytic maturation by PC1/3, PC2 and CPE in granules (4); glucose-stimulated exocytosis of zinc-stored insulin with equimolar C-peptide (5); and target-tissue glucose uptake (6).

Two features of this cascade carry translational weight. First, C-peptide is co-secreted with insulin in a strict 1:1 molar ratio but escapes first-pass hepatic clearance, so stimulated C-peptide is the standard readout of residual beta-cell function; 0.20 nmol/L (≈ 0.6 ng/mL) is widely used as a benchmark for clinically meaningful preservation [8, 9]. Second, the biosynthetic load on the beta-cell ER renders proinsulin folding unusually sensitive to ER stress, which liberates early self-peptides [2]. In NOD mice (H2*^g^*^7^) and in genetically predisposed humans, early beta-cell turnover and ER stress deliver proinsulin and insulin peptides to pancreatic draining lymph nodes, where inflammatory antigen-presenting cells (APCs) expressing CD80, CD86 and CD40 present insulin B:9-23 on I-A*^g^*^7^ or HLA-DQ8 to autoreactive CD4^+^ Th1 cells [1, 22]. These helper cells secrete interferon-*γ*, license islet macrophages, support autoantibody formation and recruit cytotoxic CD8^+^ T cells. Transgenic tolerance studies in NOD mice established a strict antigenic hierarchy: enforcing tolerance to proinsulin prevented insulitis and downstream islet-specific glucose-6-phosphatase catalytic subunit-related protein (IGRP) cytotoxicity, whereas tolerizing against IGRP alone depleted IGRP-reactive clones without halting progression [2]. Human cohorts add HLA-shaped endotypes: HLA-DR4-DQ8 carriers often seroconvert first against insulin, HLA-DR3-DQ2 carriers often against glutamic acid decarboxylase 65 (GAD65) [3]. As beta-cell lysis releases intracellular antigen, epitope spreading expands the repertoire to CD8^+^ cells targeting conserved epitopes such as IGRP_265−273_ on HLA-A*02:01 [24].

Dozens of antigen-specific immunotherapies that cured inbred NOD mice have failed in human trials [22]. Two blind spots recur: neglecting HLA diversity by advancing NOD-restricted peptides, and assuming that murine endocytic receptors keep the same cellular distribution in humans. In mice, DEC-205 (CD205/LY75) is enriched on conventional type 1 DCs (cDC1s), and comparative NOD work indicates that cDC2-directed DCIR2 targeting can generate stronger tolerogenic CD4^+^ responses than DEC-205 targeting [5, 19]. Human DEC-205, by contrast, is broadly expressed on B cells, monocytes and several DC subsets, which dilutes cDC1 selectivity; human translation therefore points to cDC1-restricted receptors such as CLEC9A (DNGR-1/CD370) and XCR1 [25, 26].

Nucleoside-modified mRNA offers a versatile way to encode multi-epitope autoantigens (Figures 2 and 3). Krienke et al. showed that replacing uridine with N1-methylpseudouridine (m1Ψ) attenuates TLR7/8 sensing and type-I interferon bursts, inducing antigen-specific Foxp3^+^ Tregs and bystander suppression in murine experimental autoimmune encephalomyelitis [16]. Transcript modification alone does not guarantee quiescence: ionizable LNPs carry intrinsic IL-6-dependent adjuvant activity [17], and analyses of autoimmune mRNA-LNPs identify carrier reactogenicity as a principal driver of in vivo tolerance failure [18, 20]. If carrier adjuvanticity or off-target APC uptake raises CD80/CD86/CD40 costimulation, then improving receptor-mediated delivery may flip immunological polarity from tolerance to accelerated destruction.

**Figure 2:**
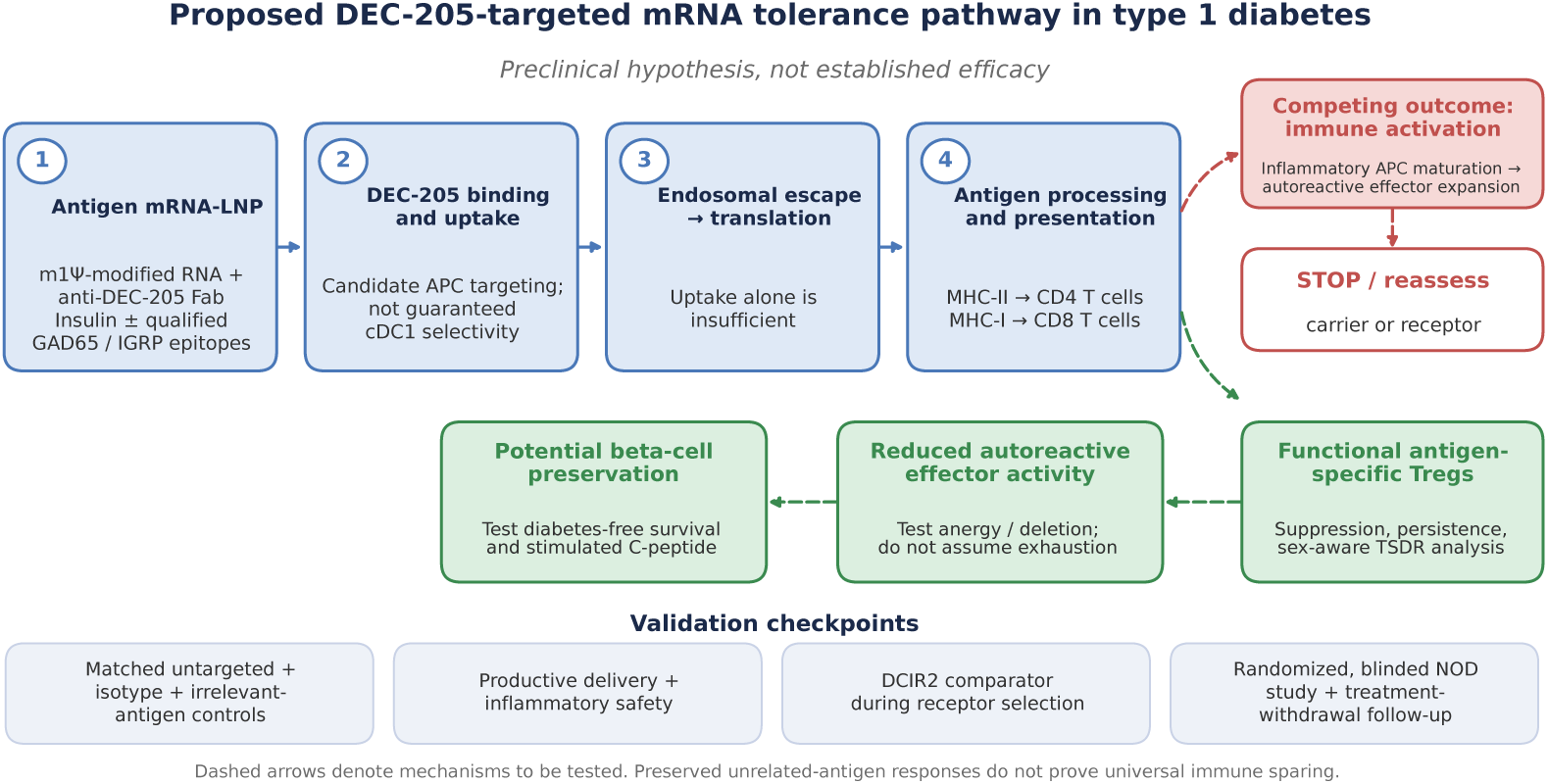
Proposed receptor-directed m1Ψ-mRNA-LNP tolerance pathway in T1D (conceptual schematic, not model output; drawn in Python/Matplotlib). AI-assisted; see Section 2.11. Antigen mRNA-LNP with anti-DEC-205 Fab (1); binding and uptake (2); endosomal escape and translation (3); dual MHC-II/MHC-I presentation (4); and Treg induction versus inflammatory APC maturation with STOP/reassess. Dashed arrows are untested mechanisms.

**Figure 3:**
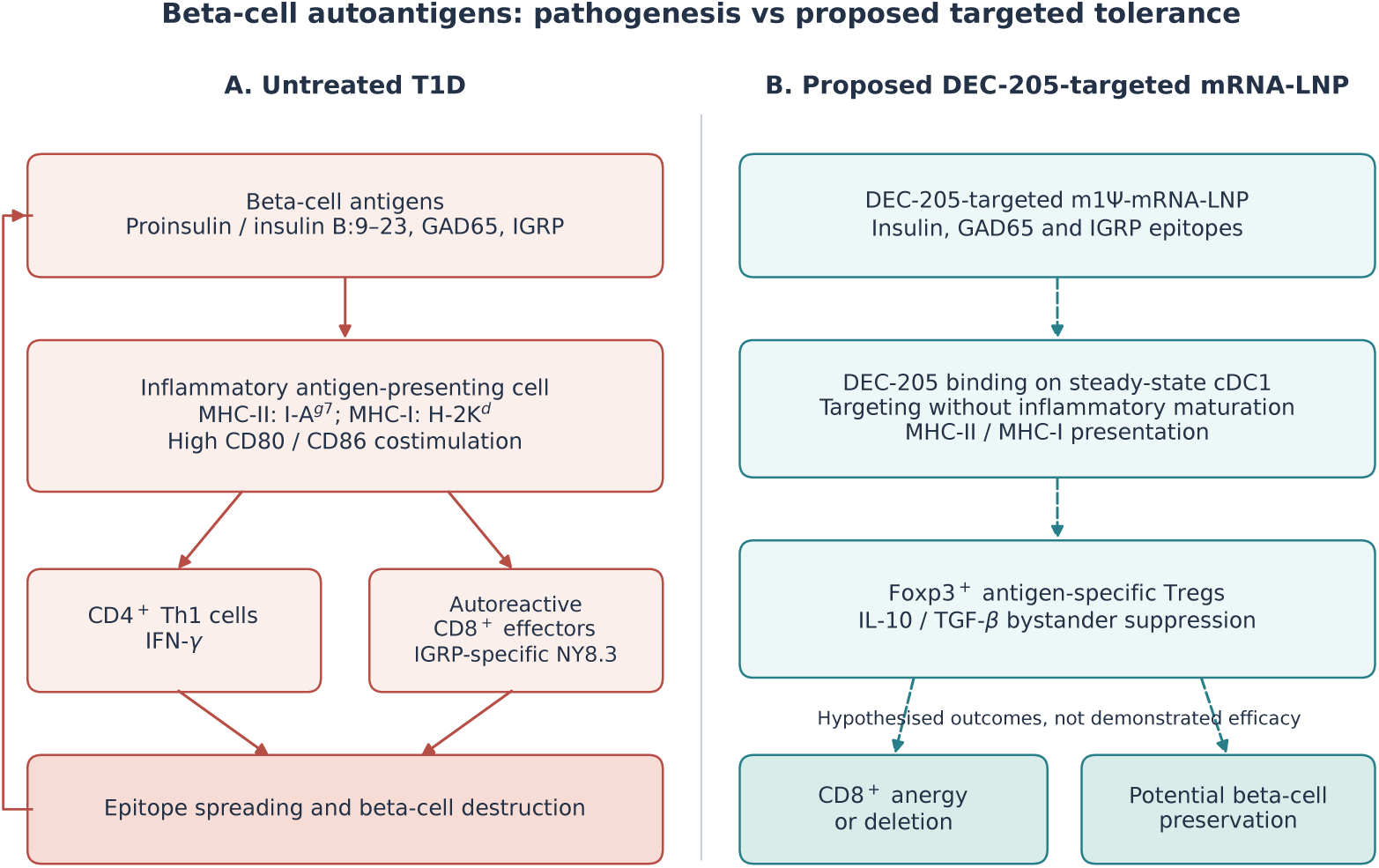
Proposed immunological role of beta-cell autoantigens (conceptual schematic, not model output; drawn in Python/Matplotlib). AI-assisted; see Section 2.11. A, untreated T1D: inflammatory APC presentation of insulin, GAD65 and IGRP on I-A*^g^*^7^/H-2K*^d^* with high CD80/CD86 expands IFN-*γ*^+^ Th1 and cytotoxic CD8^+^ effectors, driving epitope spreading. B, proposed non-inflammatory m1Ψ-mRNA-LNP delivery to steady-state cDC1s, hypothesised to expand Foxp3^+^ Tregs with IL-10/TGF-*β* bystander suppression and CD8^+^ anergy or deletion.

**Figure 4:**
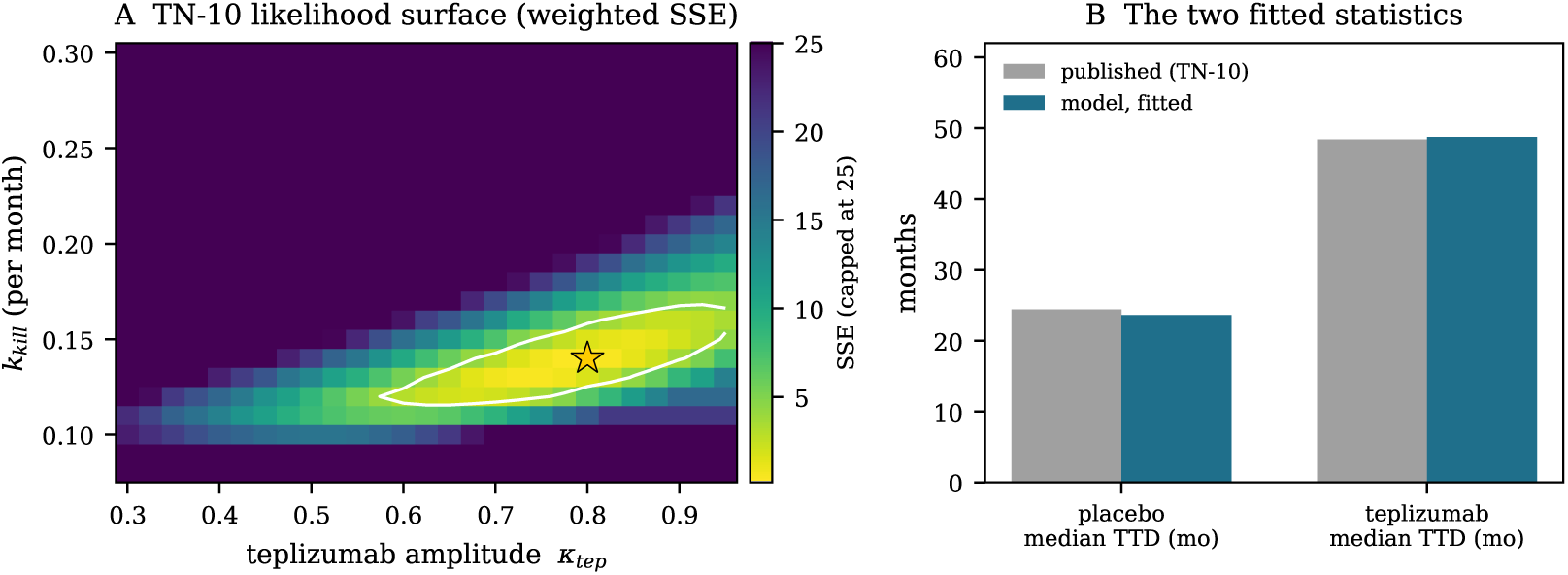
Two-compartment model. Calibration of the human module to TN-10. A, weighted sum of squares over the two fitted parameters; the white contour is the 95% likelihood region and the star is the minimum. B, the two published medians (grey) against the fitted model (teal); both were fitted. The extended-follow-up proportions are not plotted, because they are crude proportions over heterogeneous follow-up and are not comparable with the model at a fixed time (Section 3.2). Model output.

The construct this paper models is specific, and it is worth stating precisely before the model is described, because the outcome depends on the combination rather than on any single component. The payload is a multi-epitope mRNA encoding proinsulin/insulin, GAD65 and IGRP. The transcript is fully substituted with m1Ψ, which keeps TLR7/8 sensing and type-I interferon induction low [16]. The carrier is an ionizable lipid nanoparticle chosen for low intrinsic adjuvanticity, because ionizable lipids carry IL-6-dependent adjuvant activity of their own [17, 18]. The targeting element is an antibody or Fab fragment against an endocytic receptor on dendritic cells: DEC-205 or DCIR2 in the mouse, CLEC9A or XCR1 in the human [5, 25, 26]. Each of those four choices is a variable. The model’s central claim is that one of them, carrier reactogenicity, dominates the others, and that the dominance is quantitative rather than rhetorical.

The clinical setting the construct is aimed at is Stage 2 type 1 diabetes in the American Diabetes Association staging: islet autoimmunity established, with dysglycaemia that has not yet reached the diagnostic threshold for clinical diabetes (impaired fasting glucose, impaired glucose tolerance, or an HbA1c of 5.7-6.4%), and beta-cell mass still worth preserving. Stage 1 is autoimmunity with normoglycaemia, and the two are not interchangeable: the trials this paper calibrates against enrolled at Stage 2. That window matters for two reasons. The readout is stimulated C-peptide rather than time to diagnosis, and a treatment given at that point is trying to hold a reserve rather than rebuild one.

We therefore built a two-compartment ODE model of this construct and asked three questions. First, can the model be calibrated to published trial data, and does it then reproduce what it was not fitted to? Second, does separating the draining lymph node from the islet change the answer relative to a single well-mixed pool? Third, does the model reduce to a quantity that an experimenter can measure?

This paper reports one model version, every number that version produces, and the sensitivity analysis needed to say which of those numbers carry information. Three results that a model of this kind invites a reader to expect (a receptor ranking, diabetes-free survival percentages and a single adjuvanticity threshold) are shown below to follow from the assigned input values rather than from model mechanism, and the paper says so where they arise.

## 2. Materials and methods

### 2.1. Model structure

The model has eleven dynamic state variables in two anatomical compartments, integrated with an explicit Runge-Kutta (4,5) solver (SciPy solve_ivp, relative tolerance 10^−5^, absolute tolerance 10^−7^). The pancreatic draining lymph node (pDLN) compartment carries a normalised IL-6 index *C_L_*, a steady-state tolerogenic DC pool *D_t,L_*, a mature costimulation-high DC pool *D_m,L_*, antigen-specific Foxp3^+^ Tregs *R_L_* and autoreactive effectors *E_L_*. The islet compartment carries the same five quantities with subscript *I* plus functional beta-cell mass *B*. The LNP is taken up and T cells are primed in the pDLN; beta cells are killed only in the islet. Transport is explicit: islet DCs migrate to the pDLN at rate *k*_mig_ carrying their maturation phenotype, effectors traffic from pD1N to islet at *k*_traf_ and return at *k*_ret_, and Tregs traffic at *k*_traf_*_,R_* and *k_ret_*_,*R*._

This structure is motivated by the anatomy of islet autoimmunity: antigen-loaded DCs migrate from the islet to the pancreatic lymph node and prime there, and primed effectors must re-enter the islet to do damage [1, 22]. A single well-mixed pool cannot represent that, because it lets a tolerogenic signal raised in the lymph node suppress effectors that have already reached the islet. The transport rates are not fitted to data (Limitations, item 9), so the comparison in Section 3.5 should be read as a statement about model structure, not about measured tracking.

Plasma glucose and insulin are not state variables. At every right-hand-side evaluation they are obtained as the algebraic quasi-steady state of the Topp metabolic model [27]: with *I* the insulin concentration and *G* the glucose concentration,

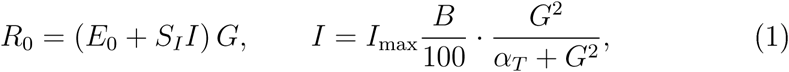

solved for *G* by bisection on [50, 750] mg/dL, with *R*_0_ = 864 mg/dL/day, *E*_0_ = 1.44/day, *S_I_* = 0.72 mL/(*µ*U*·*day), *α_T_* = 2 *×* 10^4^ (mg/dL)^2^ and *I*_max_ = 43.2 *µ*U/mL. Beta-cell mass therefore drives glycaemia, and glycaemia feeds back on beta-cell regeneration, but there is no glucose differential equation. This is a deliberate simplification. Equations (1)–(11) are written for a single pool; the eleven-state two-compartment system, with its transport terms and transport values, is given in Appendix B.

Table 1 lists the epitopes the modelled cassette encodes, with the sequence and restriction of each checked against the reference protein sequences and the primary literature. Two kinds of entry are deliberately absent because they carry no verifiable sequence: a set of preproinsulin HLA-A*02:01 CD8^+^ epitopes and HLA-DR3-DQ2-associated GAD65 determinants. They could not be verified as stated and are not included.

**Table 1:**
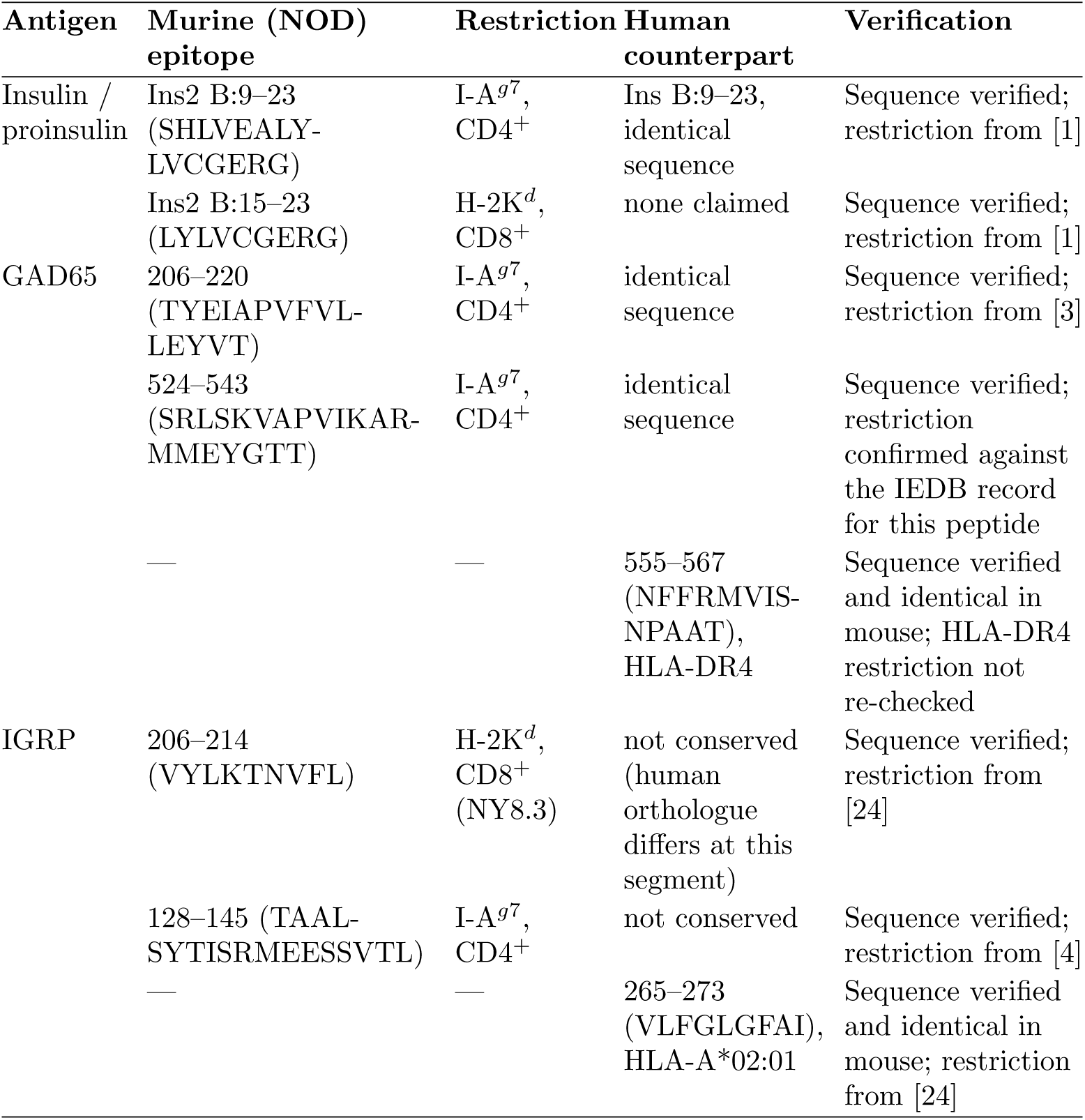
Epitopes encoded by the modelled cassette, with verification status. Sequences were checked against UniProt reference sequences (human insulin P01308, mouse insulin-2 P01326, human GAD65 Q05329, mouse GAD65 P48320, human G6PC2 Q9NQR9, mouse G6pc2 Q9Z186). Identical means the retrieved human and mouse sequences match residue for residue over the stated range. MHC restriction is taken from the cited primary reports; a restriction that was not re-checked is marked. No sequence here is a model output.

| **Antigen** | **Murine (NOD) epitope** | **Restriction** | **Human counterpart** | **Verification** |
|---|---|---|---|---|
| Insulin / proinsulin | Ins2 B:9–23 (SHLVEALY-LVCGERG) | I-A<sup>*g*7</sup>, CD4<sup>+</sup> | Ins B:9–23, identical sequence | Sequence verified; restriction from [1] |
|  | Ins2 B:15–23 (LYLVCGERG) | H-2K<sup>*d*</sup>, CD8<sup>+</sup> | none claimed | Sequence verified; restriction from [1] |
| GAD65 | 206–220 (TYEIAPVFVL-LEYVT) | I-A<sup>*g*7</sup>, CD4<sup>+</sup> | identical sequence | Sequence verified; restriction from [3] |
|  | 524–543 (SRLSKVAPVIKAR-MMEYGTT) | I-A<sup>*g*7</sup>, CD4<sup>+</sup> | identical sequence | Sequence verified; restriction confirmed against the IEDB record for this peptide |
|  | — | — | 555–567 (NFFRMVIS-NPAAT), HLA-DR4 | Sequence verified and identical in mouse; HLA-DR4 restriction not re-checked |
| IGRP | 206–214 (VYLKTNVFL) | H-2K<sup>*d*</sup>, CD8<sup>+</sup> (NY8.3) | not conserved (human orthologue differs at this segment) | Sequence verified; restriction from [24] |
|  | 128–145 (TAAL-SYTISRMEESSVTL) | I-A<sup>*g*7</sup>, CD4<sup>+</sup> | not conserved | Sequence verified; restriction from [4] |
|  | — | — | 265–273 (VLFGLGFAI), HLA-A*02:01 | Sequence verified and identical in mouse; restriction from [24] |

#### 2.2. Equations

Carrier IL-6 and the Hill maturation switch:

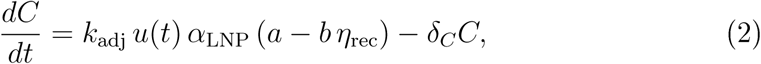

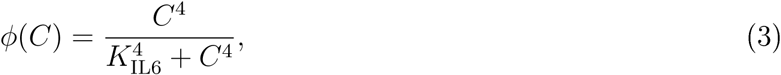

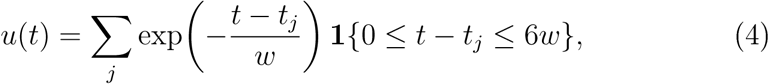

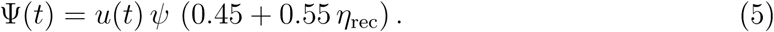

Here *k*_adj_ = 1.45, *a* = 1.45, *b* = 0.50, *K*_IL6_ = 0.55, *w* is the pulse width (0.85 weeks in the NOD module, 0.95 months in the human module), and *ψ* is an antigen-expression multiplier. Equations (2)-(5) are written exactly as implemented, including the two empirical constants 1.45 and 0.50 in the adjuvanticity term; these constants have no mechanistic derivation and are discussed in Section 5.

#### DC pools

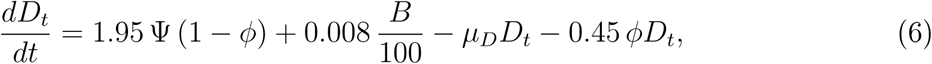

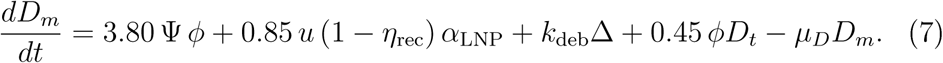

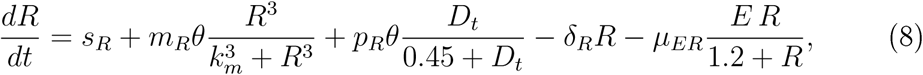

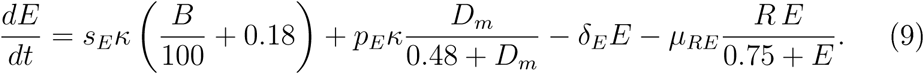

*θ* is a TSDR-maintenance multiplier fixed at 1; *κ* is a pharmacological modifier used only in the two human comparator arms (Section 2.3).

#### Beta-cell mass

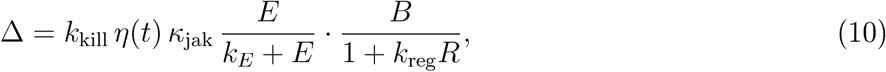

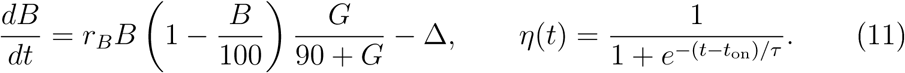

The immunological balance is reported as *R*(*t*) = *T*_reg_*/T*_eff_ .

Two features of Equations (2)-(11) determine everything that follows, and we state them plainly rather than leaving them for the reader to discover. First, *α*_LNP_ enters the IL-6 source linearly and *ϕ* is monotone in *C*, so the maturation switch trips at a value of *α*_LNP_ that can be written in closed form (Section 2.9). Second, the receptor enters the model only through *η*_rec_ and through the two constants *b* = 0.50 and 0.55 in Equations (2) and (5). There is no separate DCIR2 module, no cDC2-specific Treg-skewing term, and no receptor-specific kinetic parameter. Any difference between receptors in this model is a difference in the numbers assigned to them.

### 2.3. Arms and dosing

Ten arms were simulated. The NOD module runs from Week 0 to Week 40 with dosing at Weeks 6, 8, 10, 12 and 16 and the primary endpoint read at Week 30. The human module runs from Month 0 to Month 60 with dosing at Months 1, 2.5, 4, 6 and 12 and the endpoint read at Month 60.

The NOD endpoint is *B* ≤ 18% of baseline, which is the mass at which the algebraic glucose solution first exceeds 250 mg/dL in this parameterisation (overt diabetes). The human endpoint is *B* ≤ 20%, the modelled correlate of stimulated C-peptide ≤ 0.20 nmol/L; the model maps *B* to C-peptide as *B/*100 nmol/L.

The two human pharmacological comparators use hand-set pharmacodynamic modifiers, not fitted pharmacokinetics: teplizumab, *κ*_CD3_(*t*) = 1 − 0.78 *e*^−^*^t/^*^36^ (partial CD8^+^ modulation waning over roughly three years, following the design of the TN-10 programme [8]); baricitinib, *κ*_jak_ = 0.08 for *t* ≤ 12 months and 1 thereafter (JAK1/2 blockade during a 12-month course, with rebound after withdrawal, following BANDIT [12]). These arms are calibration targets for the qualitative shape of a clinical effect. They are not predictions, because the modifier curves were chosen by hand.

### 2.4. Virtual cohort as parametric uncertainty

Each arm was run over 100 draws of the four individual-variation factors: multiplicative lognormal factors on effector priming (*s_E_*, *p_E_*; *σ* = 0.15), on beta-cell killing (*k*_kill_; *σ* = 0.18) and on Treg expansion (*m_R_*, *p_R_*; *σ* = 0.12), plus a lognormal factor on baseline beta-cell mass (*σ* = 0.05). Draws were generated by Latin hypercube and were shared across arms (common random numbers), so arm contrasts are paired. We report the fraction of draws that remain free of the endpoint and the median and 5th-95th percentile of Week-30 beta-cell mass and of *R*.

This construction deserves a plain description. It is a parametric uncertainty sample, not a cohort of virtual animals. The model has no stochastic extinction, no inter-animal variation in the immune parameters that set the phenotype, and no demographic structure. A figure such as "100% of draws free of the endpoint" therefore means that the endpoint was not reached anywhere in the sampled region of four nuisance parameters. It is not a probability of clinical benefit, and we do not report it as one.

### 2.5. Two-dimensional design plane

The design plane was mapped on a grid of 91 values of *α*_LNP_ from 0 to 0.90 and 20 values of *η*_rec_ from 0.05 to 1.00, at the deterministic parameter set (all individual-variation factors = 1), with the NOD dosing schedule. At each grid point we recorded peak IL-6 and Week-30 beta-cell mass. Two boundaries were extracted: the STOP-gate boundary, the smallest *α*_LNP_ at which peak IL-6 reaches *K*_IL6_, i.e. the maturation switch reaches 50% occupancy; and the endpoint boundary, the smallest *α*_LNP_ at which Week-30 beta-cell mass falls below 20%.

### 2.6. Global sensitivity analysis

Eight parameters were varied uniformly over ranges spanning roughly a factor of two to three around their nominal values: *α*_LNP_ ∈ [0, 0.90], *η*_rec_ ∈ [0.05, 1.00], *ψ* ∈ [0.60, 1.20], *k*_kill_ ∈ [0.13, 0.40], *k*_reg_ ∈ [0.80, 2.50], *µ_RE_* ∈ [0.12, 0.36], *s_E_* ∈ [0.10, 0.28] and *r_B_* ∈ [0.008, 0.022]. Three outputs were recorded on the anti-DEC-205 configuration: Week-30 beta-cell mass, Week-30 *R*, and peak IL-6.

Variance was decomposed with Saltelli–Jansen Sobol*^′^* estimators on a scrambled Sobol*^′^* sequence with *N* = 128 base samples (1280 model runs per output), reporting first-order (*S*_1_) and total (*S_T_* ) indices. As an estimator-independent check, partial rank correlation coefficients (PRCC) were computed on a 160-point Latin hypercube with the same ranges. The same parameters, ranges, estimators and sample sizes were applied to the two-compartment model (anti-DEC-205 arm, NOD module); the results are in Appendix C.

### 2.7. Boundary uncertainty propagation

To ask whether the boundary is a number or a distribution, the STOP-gate boundary was recomputed for 50 Latin-hypercube draws of the eight parameters, scanning *α*_LNP_ in steps of 0.025 at each draw’s own *η*_rec_. The resulting distribution is reported as a median with a 90% interval. The endpoint boundary was computed in the same pass.

### 2.8. Receptor-swap null test

The anti-DEC-205 arm was assigned (*α, η, ψ*) = (0.11, 0.86, 1.00) and the anti-DCIR2 arm (0.10, 0.92, 1.08). Each arm was then re-run with the other arm’s triple, with the receptor label unchanged. If the ranking is a property of the model, it must survive the swap. If it is a property of the assigned inputs, it must swap with them.

### 2.9. Closed-form boundary

The IL-6 equation of the well-mixed model is linear in the carrier drive, d*C/*d*t* = *k*_adj_ *u*(*t*) *α*_LNP_(*a* − *bη*_rec_) − *δ_C_C*, where *u*(*t*) = *g s*(*t*), *s*(*t*) is the dosing profile and *g* = 2.30 is the dose gain the code applies. At a given *α*_LNP_ the peak is therefore *C*_peak_ = *k*_adj_ *α*_LNP_ (*a* − *bη*_rec_) *P* , where *P* is the peak of the response to a unit drive over the actual dosing schedule, and setting *C*_peak_ = *K*_IL6_ gives

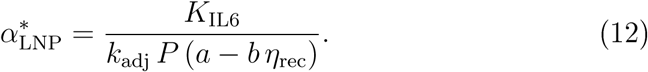

*P* has to be computed, not assumed quasi-steady. The pulse decays on the same timescale as IL-6 (width 0.85 wk against clearance 1.10 wk^−1^), so the response never approaches its quasi-steady value *g u*^∗^*/δ_C_* = 2.309, where *u*^∗^ = 1.104 is the maximum of the profile itself; solving the linear equation over the five-dose NOD schedule gives *P* = 1.073, which is 0.465 of that value, with each dose two weeks after the last starting from about a tenth of the previous peak. With *δ_C_* = 1.10, *k*_adj_ = 1.45, *a* = 1.45, *b* = 0.50 and *K*_IL6_ = 0.55, Equation (12) gives *α*^∗^ = 27.7% at *η*_rec_ = 0.35, 34.7% at 0.86 and 37.2% at 1.00.

Evaluating the same expression with the quasi-steady value of the profile maximum alone (*u*^∗^ = 1.104, dose gain omitted) would give 29.6%, 37.0% and 39.8%. Those numbers sit close to the simulation for the wrong reason: dropping the gain and ignoring the transient are errors of comparable size acting in opposite directions, and their cancellation is arithmetic, not physics. The form above includes both.

### 2.10. Calibration to published trial data

The human module was calibrated to the TN-10 trial summary statistics rather than to individual participant data, which are not public. Two targets were fitted: the median time from randomisation to clinical diagnosis, 24.4 months under placebo and 48.4 months under a single 14-day course of teplizumab [8]. Two parameters were free: the beta-cell killing rate *k*_kill_ and the amplitude *κ*_tep_ of the teplizumab modifier *κ*_CD3_(*t*) = 1 − *κ*_tep_*e*^−^*^t/^*^36^. Because the targets are medians of a monotone process, the objective was evaluated with deterministic solves, which makes it smooth; a 23 × 27 grid over the two parameters was searched and the 95% likelihood region taken as the set with weighted sum of squares within Δ*χ*^2^ = 3.84 of the minimum. The trade-off between the two parameters inside that region is reported as a correlation.

PROTECT and BANDIT were not used in fitting. The week-78 stimulated C-peptide difference from PROTECT (0.13 pmol/mL, 95% CI 0.09–0.17) [11] and the BANDIT week-48 C-peptide values [12] serve only as qualitative checks on the direction of the modelled effect (Section 5, items 2 and 7). The TN-10 extended follow-up [9] is not used as a fixed-time check. That report gives crude proportions diagnosed by the end of follow-up (22 of 44 teplizumab-treated participants, 7 of 32 on placebo, median 923 days, durations varying widely). A crude proportion is not a Kaplan–Meier estimate at a common time, so comparing it with the model at 30.3 months would compare two different quantities. Source values are tabulated in the supplementary calibration file.

### 2.11. Software and reproducibility

The single Python file (Python 3, NumPy, SciPy) implements both models and generates the data tables and plots, with fixed seeds. Instinct (AI service; version not recorded) assisted code implementation from the authors’ specifications, simulation execution and data plotting. The equations, parameters and analysis procedures are reported above and in Appendices B–C; the code is supplementary material. Figures 1–3 are separate conceptual schematics redrawn using Instinct-assisted Matplotlib code, not model outputs. Authors retain responsibility for verification and interpretation.

## 3. Results

### 3.1. The model integrates and the arms separate by gate status (well-mixed model)

Table 2 and Figures 5-6 and 9-12 report the well-mixed model of Section 2.1: the comparator against which the two-compartment model is tested, kept in view because the size of the difference between the two structures is one of this paper’s results, and because the gate logic is identical in both. The two-compartment outcomes for the same arms are in Section 3.5 and Figure 7, and the calibrated two-compartment human module carries the prediction in Section 3.10. Where a number appears for both structures, the two-compartment number is the model’s answer and the well-mixed number is the comparison.

**Figure 5:**
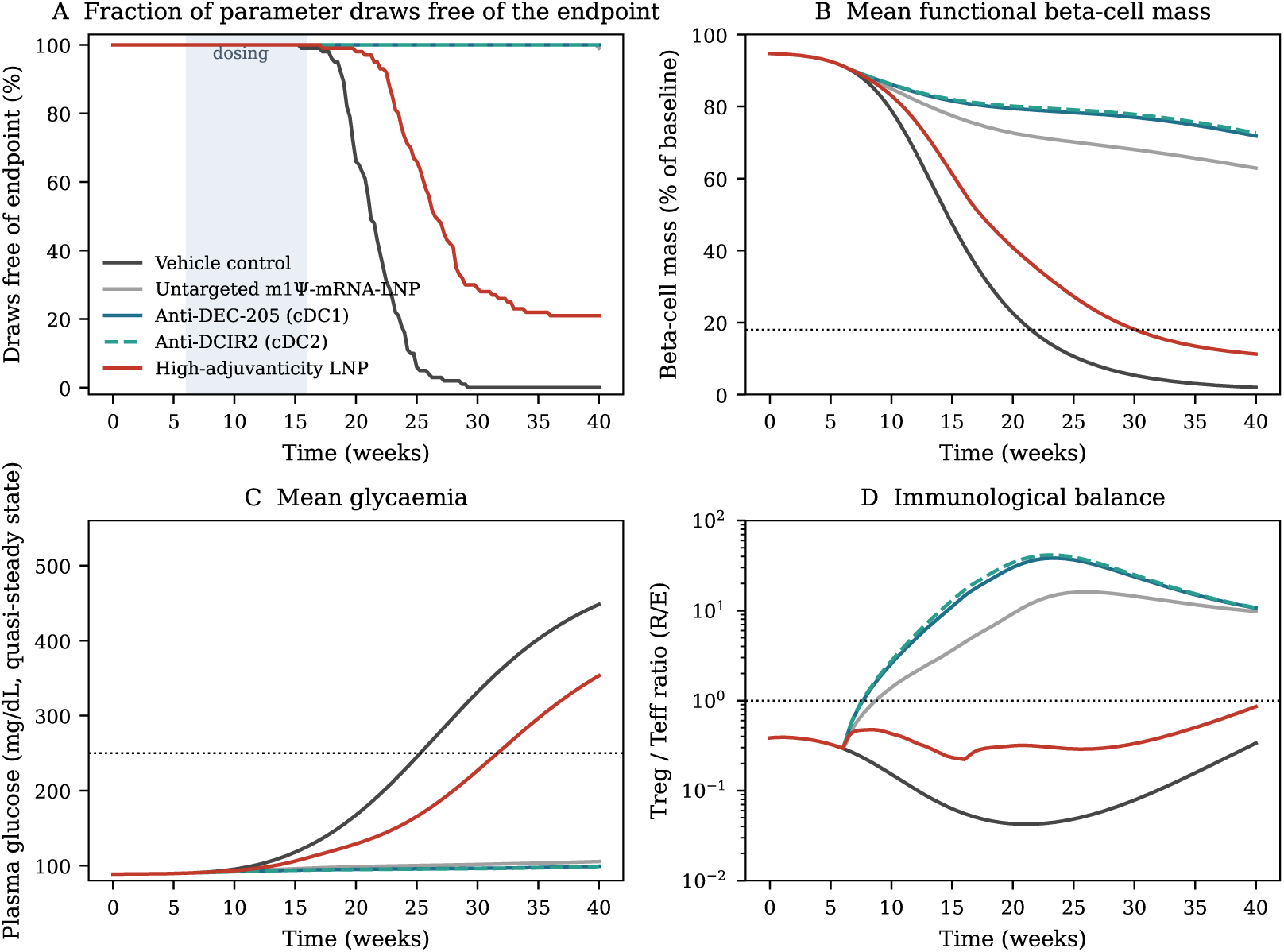
Well-mixed model. NOD module, Weeks 0-40, *n* = 100 shared draws per arm; shaded band marks the dosing window. A, fraction of parameter draws free of the endpoint (*B >* 18%); the anti-DEC-205 and anti-DCIR2 curves overlie at 100%. B, mean functional beta-cell mass; dotted line is the endpoint. C, mean plasma glucose from the algebraic quasi-steady state; dotted line is 250 mg/dL. D, mean *T*_reg_*/T*_eff_ on a logarithmic axis; dotted line is unity. All panels are model output.

**Figure 6:**
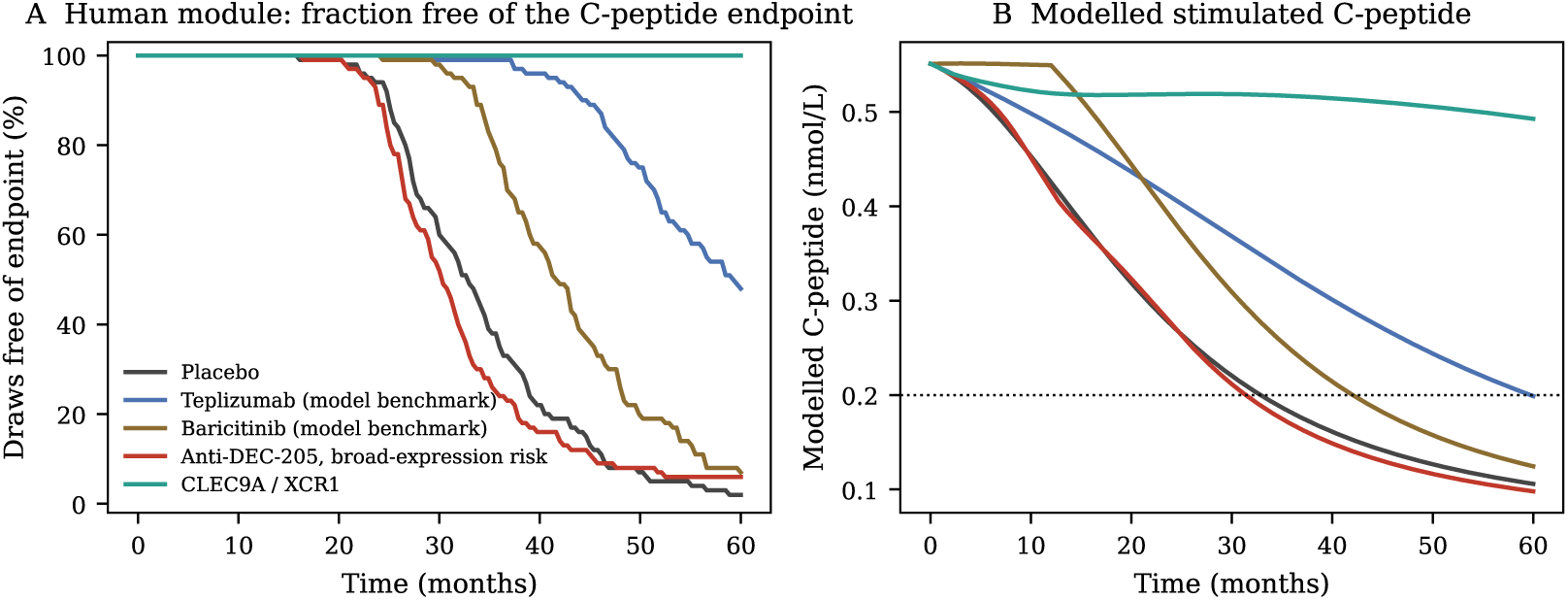
Well-mixed model (the calibrated two-compartment human module is Figure 4 and Section 3.2). Human Stage 2 module, Months 0-60. A, fraction of parameter draws free of the C-peptide endpoint. B, modelled stimulated C-peptide (*B/*100 nmol/L); dotted line is 0.20 nmol/L. The teplizumab and baricitinib curves are produced by hand-set pharmacodynamic modifiers and are calibration targets, not predictions. All panels are model output.

**Figure 7:**
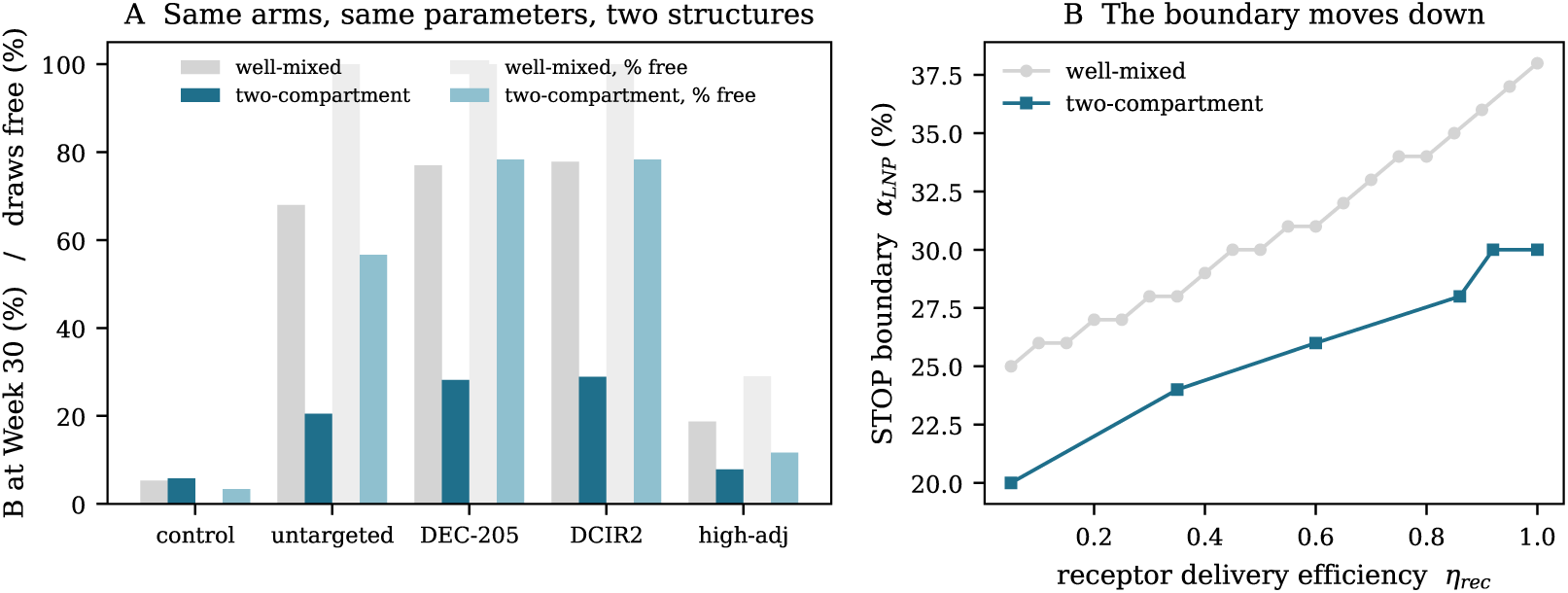
Two-compartment model, against the well-mixed bars of Table 2. Two compartments versus one well-mixed pool, same arms, same parameters and the same parameter draws. A, Week-30 beta-cell mass (left pair of bars per arm) and fraction of parameter draws free of the endpoint (right pair). B, STOP-gate boundary against receptor delivery efficiency for both structures. Model output.

**Figure 8:**
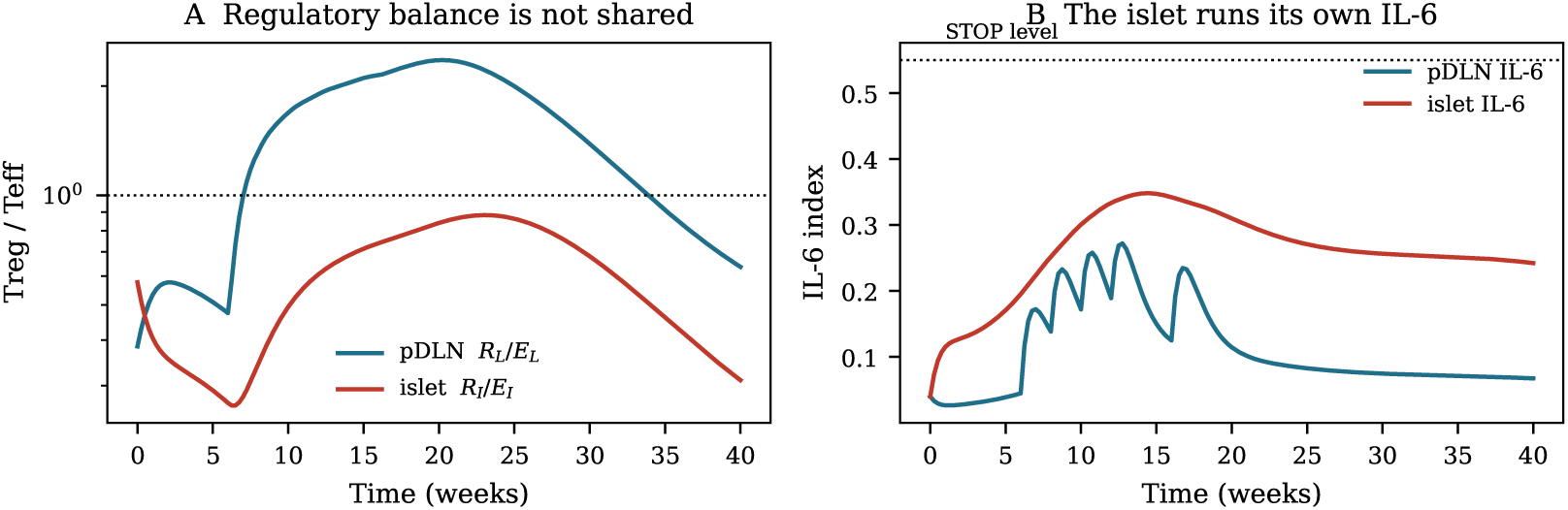
Two-compartment model. What the second compartment adds, anti-DEC-205 arm, deterministic parameters. A, *T*_reg_*/T*_eff_ in the pDLN and in the islet; the islet never reaches unity. B, IL-6 index in each compartment, with the STOP level marked. Model output.

**Figure 9:**
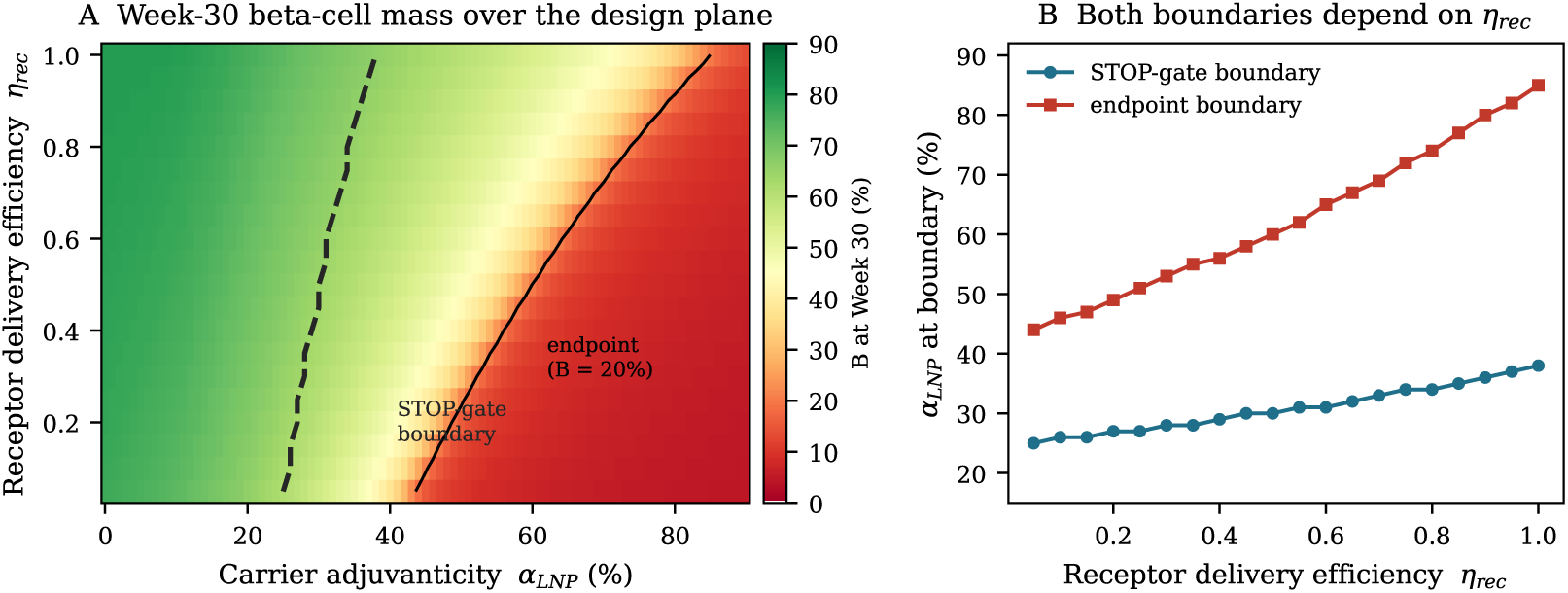
Well-mixed model. Design plane, NOD module, deterministic parameters. A, Week-30 beta-cell mass over carrier adjuvanticity *α_LNP_* and receptor delivery efficiency *η_rec_*; the dashed line is the STOP-gate boundary (peak IL-6 reaching *K_IL_*_6_) and the solid contour is the endpoint (*B* = 20%). B, both boundaries as functions of *η_rec_*. Model output.

**Table 2:**
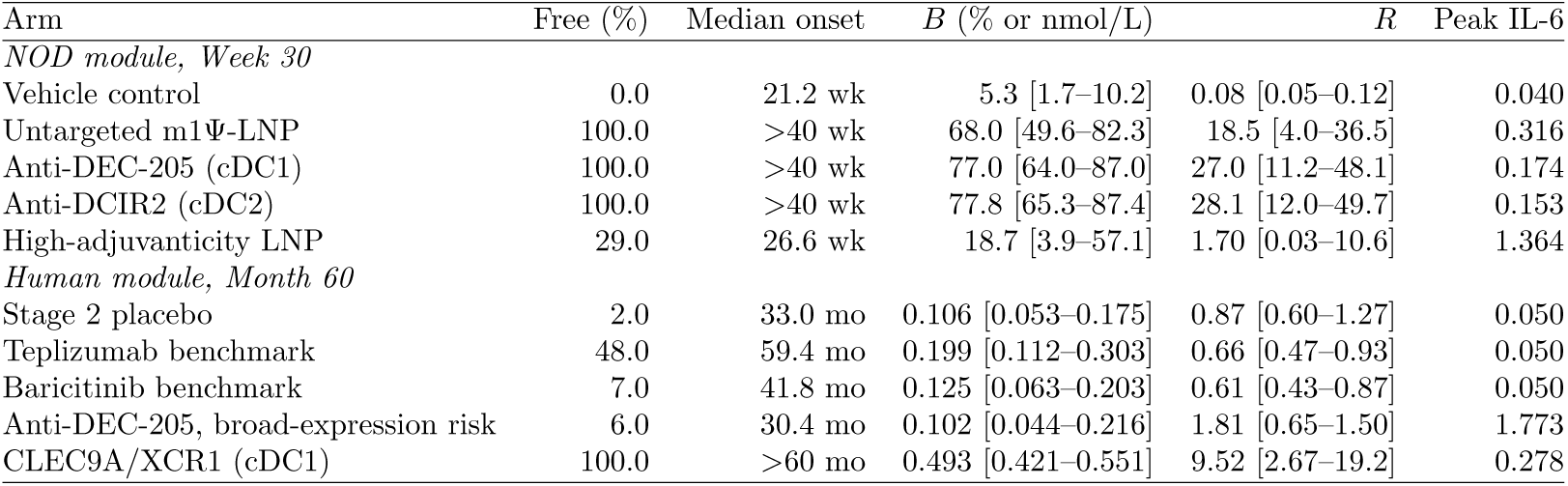
Virtual-cohort outcomes of the **well-mixed model** (Section 2.1); the two-compartment outcomes for the same arms are in Section 3.5 and Figure 7. NOD arms read at Week 30, human arms at Month 60; *n* = 100 shared Latin-hypercube draws per arm. Beta-cell mass in % of baseline (human: modelled C-peptide in nmol/L); *R* = *T_reg_/T_eff_* ; brackets are 5th–95th percentiles across draws (a mean can lie outside its percentile interval when the distribution is strongly skewed, as for *R* in the broad-expression arm). Peak IL-6 is a normalised index; the STOP gate trips at 0.55. All values are model output. Arm parameters (*α_LNP_ /η_rec_*): untargeted 0.16/0.35, anti-DEC-205 0.11/0.86, anti-DCIR2 0.10/0.92, high-adjuvanticity 0.84/0.80, CLEC9A/XCR1 0.14/0.90, human anti-DEC-205 broad-expression risk 0.72/0.42.

| Arm | Free (%) | Median onset | *B* (% or nmol/L) | *R* | Peak IL-6 |
|---|---|---|---|---|---|
| *NOD module, Week 30* |  |  |  |  |  |
| Vehicle control | 0.0 | 21.2 wk | 5.3 [1.7–10.2] | 0.08 [0.05–0.12] | 0.040 |
| Untargeted m1Ψ-LNP | 100.0 | >40 wk | 68.0 [49.6–82.3] | 18.5 [4.0–36.5] | 0.316 |
| Anti-DEC-205 (cDC1) | 100.0 | >40 wk | 77.0 [64.0–87.0] | 27.0 [11.2–48.1] | 0.174 |
| Anti-DCIR2 (cDC2) | 100.0 | >40 wk | 77.8 [65.3–87.4] | 28.1 [12.0–49.7] | 0.153 |
| High-adjuvanticity LNP | 29.0 | 26.6 wk | 18.7 [3.9–57.1] | 1.70 [0.03–10.6] | 1.364 |
| *Human module, Month 60* |  |  |  |  |  |
| Stage 2 placebo | 2.0 | 33.0 mo | 0.106 [0.053–0.175] | 0.87 [0.60–1.27] | 0.050 |
| Teplizumab benchmark | 48.0 | 59.4 mo | 0.199 [0.112–0.303] | 0.66 [0.47–0.93] | 0.050 |
| Baricitinib benchmark | 7.0 | 41.8 mo | 0.125 [0.063–0.203] | 0.61 [0.43–0.87] | 0.050 |
| Anti-DEC-205, broad-expression risk | 6.0 | 30.4 mo | 0.102 [0.044–0.216] | 1.81 [0.65–1.50] | 1.773 |
| CLEC9A/XCR1 (cDC1) | 100.0 | >60 mo | 0.493 [0.421–0.551] | 9.52 [2.67–19.2] | 0.278 |

All ten arms integrated without numerical failure across the full horizon. Table 2 reports the Week-30 (NOD) and Month-60 (human) outcomes. Two features stand out.

First, the arms separate almost entirely by gate status rather than by receptor. Every arm whose peak IL-6 stayed below 0.55 left 100% of draws free of the endpoint: untargeted LNP, anti-DEC-205 and anti-DCIR2 in mice, and CLEC9A/XCR1 in humans. The two arms that tripped the gate, the high-adjuvanticity murine arm (1.364) and the broad-expression-risk human DEC-205 arm (1.773), lost the majority of draws (29.0% and 6.0% free).

Second, and this is the uncomfortable result, the model does not resolve the two murine receptors. Anti-DEC-205 and anti-DCIR2 differ by 0.8 percentage points of Week-30 beta-cell mass (77.0 vs 77.8) and 1.1 units of *R* (27.0 vs 28.1), against 5th-95th percentile widths of about 23 percentage points and 37 units. Both arms are saturated at 100% endpoint-free, so no discrimination is possible at the endpoint that matters. The ordering is real in the sense that it is reproducible, and it is the ordering that was entered through the three parameters listed in Section 2.3.

### 3.2. Calibration to TN-10, and what it exposes

The fit converged with both medians matched to within one month: *k*_kill_ = 0.140 month^−1^ (95% region 0.120-0.160) and *κ*_tep_ = 0.800 (region 0.575-0.950), predicting a placebo median of 23.6 months against 24.4 observed and a teplizumab median of 48.8 against 48.4 (Figure 4). The weighted sum of squares was 0.16 on two targets with zero residual degrees of freedom, so this is an interpolation, not a test. Inside the 95% region the two parameters trade off at *ρ* = 0.79: a slower killing rate can be offset by a weaker drug effect. Two summary statistics cannot separate them, and we do not pretend otherwise.

The obvious out-of-sample check on this calibration is the trial’s extended follow-up, and it cannot be made in a defensible form. The published extended-follow-up figures are crude proportions diagnosed by the end of follow-up, 22 of 44 teplizumab-treated participants and 7 of 32 on placebo, over a median of 923 days with individual durations varying widely [9]. Because those are not survival estimates at a common horizon, a comparison with the model at a fixed 30.3 months is not supported.

What survives is structural rather than numerical. Nothing in the equations lets protection wane: once *κ*_CD3_ slows killing, the treated arm follows a delayed copy of the untreated trajectory rather than a partial effect that erodes. The model therefore separates the arms almost completely or not at all, with nearly every draw in the treated arm remaining free until the fitted median at 48.8 months and then crossing together. Whether the real effect erodes over the extended follow-up in a way the model cannot represent is a fair question, but it is not one this paper can settle, because the published quantities that would settle it are not reported at a common evaluation time. A waning or exhaustion term is the natural structural extension; identifying it would need individual-level time-to-diagnosis data that the model does not have, and we do not add a parameter we cannot constrain.

### 3.3. Trajectories of the well-mixed model

Figure 5 shows the NOD module. Panel A gives the fraction of parameter draws free of the endpoint over time; panels B-D give mean beta-cell mass, mean glycaemia and mean *R*.

The untreated arm loses beta-cell mass from about Week 12 and is below the endpoint in every draw by Week 27 (median onset Week 21.2), reaching 5.3% residual mass and 445 mg/dL by Week 40. That trajectory is faster than published NOD natural history, in which female mice typically reach 70-80% diabetes incidence by Week 30 rather than 100% by Week 27. The model is therefore not calibrated to NOD incidence, and the untreated arm should be read as a qualitative reference, not as a natural-history reproduction.

The three sub-threshold LNP arms all plateau between 62% and 78% residual mass at Week 40, with *R* between 10 and 30, and their glucose curves remain below 100 mg/dL. The supra-threshold arm behaves as an accelerating vaccine: beta-cell mass crosses the endpoint around Week 20-25 and glycaemia rises above 300 mg/dL, with *R* collapsing toward unity and then below it.

### 3.4. The well-mixed human module

Figure 6 shows the human module. The placebo arm loses the endpoint in all but 2.0% of draws (median onset Month 33.0, modelled C-peptide 0.106 nmol/L at Month 60). The teplizumab benchmark retains 48.0% of draws and 0.199 nmol/L; the baricitinib benchmark retains 7.0% and 0.125 nmol/L. The CLEC9A/XCR1 arm remains endpoint-free in every draw with 0.493 nmol/L.

The ordering of the two comparators is consistent with their trials in direction (both slow progression relative to placebo; teplizumab more so), but the magnitudes are not calibrated and should not be compared with reported effect sizes. Baricitinib’s trajectory shows a step at Month 12, which is the withdrawal of the modelled JAK blockade, not a clinical observation.

### 3.5. Two compartments versus one well-mixed pool

Running the same five NOD arms with the same parameter values on the two structures changes the answer materially (Figure 7). Week-30 beta-cell mass, as the mean over the same parameter draws in both structures, falls under anti-DEC-205 from 77.0% in the well-mixed model to 29.4% in the two-compartment model, under anti-DCIR2 from 77.8% to 30.1%, and under the untargeted LNP from 68.0% to 22.9%. The fraction of parameter draws free of the endpoint falls from 100% to 77.0% for both targeted arms. The adjuvanticity boundary moves down with it, from 25-38% across the receptor range to 20-30%.

The mechanism is visible in the compartment split (Figure 8). The LNP is taken up in the pDLN, so the tolerogenic DC pool is raised there and not in the islet; islet DCs see only antigen released by dying beta cells. The result is that regulatory dominance is a local property: at Week 30 the anti-DEC-205 arm runs at *R_L_/E_L_* = 1.39 in the lymph node but only *R_I_/E_I_* = 0.68 in the islet, below unity. The islet also generates its own IL-6 from killing, reaching an index of 0.49 in the untreated arm against the STOP level of 0.55, so a substantial part of the gate’s budget is spent before any carrier arrives.

The direction of this result is robust to the parameter values, because it follows from where the drug acts. Its magnitude is not: the transport rates are unfitted, and a slower effector influx would raise islet beta-cell mass toward the well-mixed value. We therefore report the comparison as a structural finding (the well-mixed model is optimistic because it lets lymph-node tolerance suppress islet effectors) and not as a quantitative prediction.

### 3.6. The adjuvanticity boundary is a curve, not a number (well-mixed model)

Figure 9 maps the design plane. Week-30 beta-cell mass falls monotonically with *α*_LNP_ at every *η*_rec_, and both boundaries move with *η*_rec_: the STOP-gate boundary runs from 25% at *η*_rec_ = 0.05 to 38% at *η*_rec_ = 1.00, and the endpoint boundary from 44% to 85%.

There is no single threshold in this model: the boundary is a monotone curve in *η_rec_*. At the receptor efficiency assigned to anti-DEC-205 (0.86) the STOP-gate boundary is 35%; at the anti-DCIR2 value (0.92) it is 38%.

### 3.7. The boundary under parameter uncertainty (well-mixed model)

Propagating the eight-parameter uncertainty moves the boundary further. Across 50 draws the STOP-gate boundary had a median of 31.2% with a 90% interval of 27.5-37.5%, and the endpoint boundary a median of 60.0% with a 90% interval of 45.2-82.5% (Figure 10). Every draw produced a finite boundary, so the boundary is not an artefact of one parameter set, but its location is uncertain by about ten percentage points.

**Figure 10:**
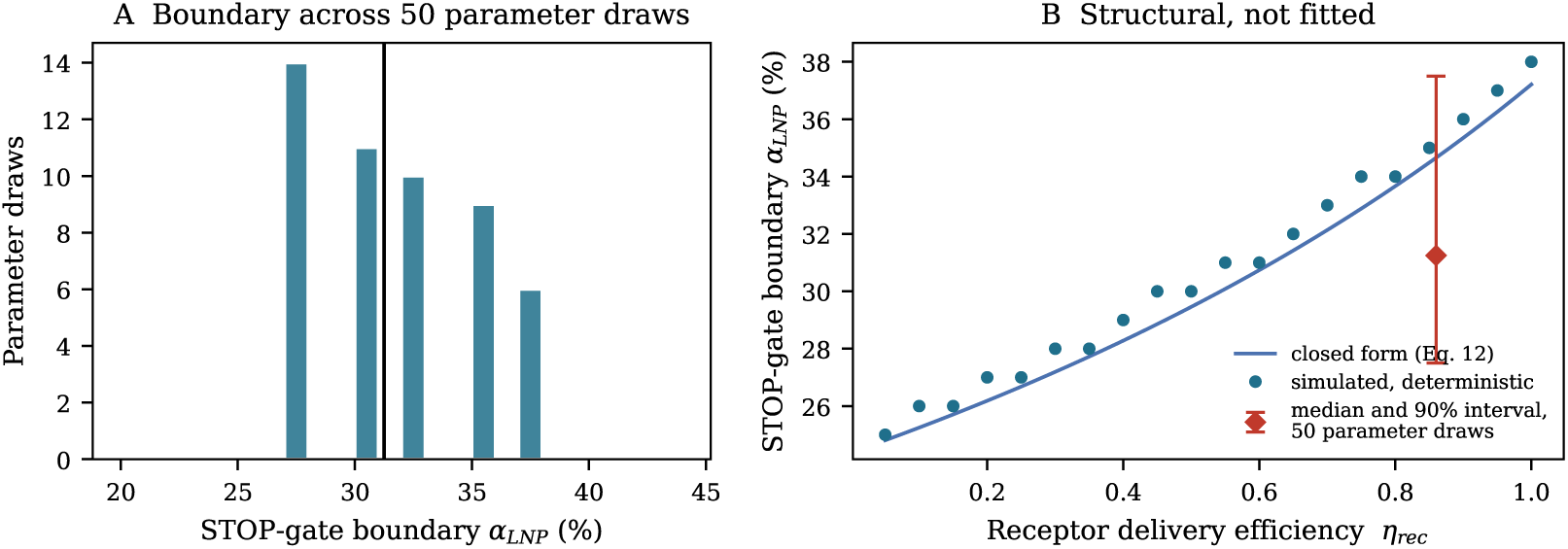
Well-mixed model. Uncertainty in the adjuvanticity boundary. A, distribution of the STOP-gate boundary over 50 Latin-hypercube draws of eight parameters; the solid line is the median (31.2%). B, the boundary against *η_rec_*: closed-form prediction (Equation 12), deterministic simulation, and the median with 90% interval from the uncertainty propagation. Model output.

Panel B of Figure 10 shows that the closed form of Section 2.9 tracks the simulated boundary across the receptor range (27.7% predicted against 28% simulated at *η_rec_* = 0.35; 34.7% against 35% at 0.86; 37.2% against 38% at 1.00), within the two-point grid on which the boundary is read. This result concerns the model, not biology: the boundary is fixed by IL-6 clearance, adjuvanticity gain and the transient factor, so it has no independent empirical content.

### 3.8. What controls the output: dependence on model structure

In the well-mixed model (Figure 11, Table 3), *α_LNP_* dominates Week-30 beta-cell mass (*S*_1_ = 0.688, *S_T_* = 0.777); no biological parameter exceeds 0.09 first-order. For peak IL-6 its *S*_1_ is 0.920. For *R*, *µ_RE_* (*S*_1_ = 0.139, *S_T_* = 0.292) and *s_E_* (*S_T_*= 0.175) join *α_LNP_* (*S*_1_ = 0.495).

**Figure 11:**
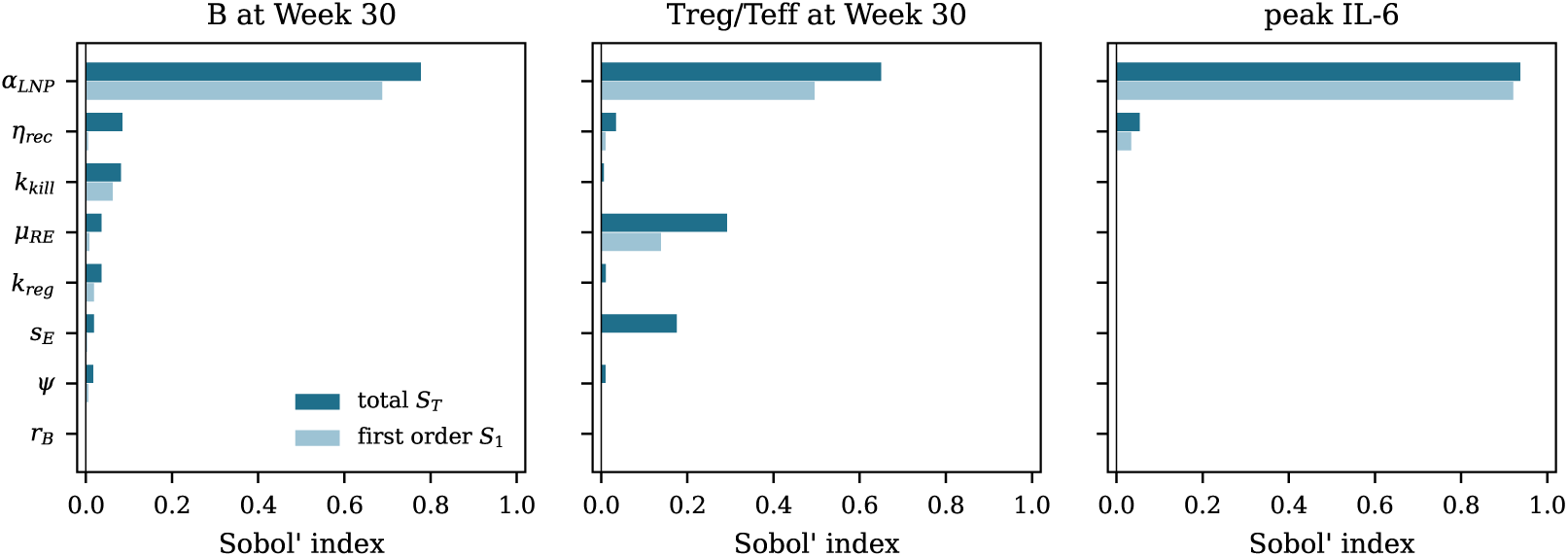
Well-mixed model. Sobol^′^ variance decomposition over eight parameters on the anti-DEC-205 configuration (*N* = 128 base samples, 1280 runs per output). Bars show total (*S_T_* ) and first-order (*S*_1_) indices; parameters are ordered by their total effect on Week-30 beta-cell mass in all three panels. Small negative first-order estimates were set to zero for display. Model output.

**Table 3:** Sobol^′^ indices for the three outputs of the well-mixed model (first-order *S*_1_ / total *S_T_* ). Ranges as in Section 2.6. Model output.

| **Parameter** | *B* **at Week 30** | *T*<sub>reg</sub>/*T*<sub>eff</sub> | **Peak IL-6** |
|---|---|---|---|
| *α*<sub>LNP</sub> | 0.688 / 0.777 | 0.495 / 0.650 | 0.920 / 0.937 |
| *η*<sub>rec</sub> | 0.005 / 0.085 | 0.010 / 0.035 | 0.034 / 0.054 |
| *ψ* | 0.006 / 0.017 | −0.001 / 0.010 | 0.000 / 0.000 |
| *k*<sub>kill</sub> | 0.062 / 0.081 | −0.005 / 0.006 | 0.000 / 0.000 |
| *k*<sub>reg</sub> | 0.019 / 0.036 | −0.004 / 0.011 | 0.000 / 0.000 |
| *μ*<sub>*RE*</sub> | 0.008 / 0.037 | 0.139 / 0.292 | 0.000 / 0.000 |
| *s*<sub>*E*</sub> | 0.003 / 0.019 | −0.005 / 0.175 | 0.000 / 0.000 |
| *r*<sub>*B*</sub> | 0.001 / 0.000 | 0.000 / 0.000 | 0.000 / 0.000 |

**Table 4:** Entry-state sweep, human module at fitted parameters, read at Month 24. *B*_24_ is mean modelled beta-cell mass as a percentage of normal; Δ*B* is the difference from the untreated control in percentage points; "free" is the fraction of the 60 parameter draws still above the C-peptide endpoint. The last two rows are deliberately discordant entry states: mass preserved with function lost, and mass lost with function partly compensated. Model output.

| Entry state |  | Anti-DEC-205 |  |  | Anti-DCIR2 |  | High adjuvanticity |  |
| *B*<sub>0</sub> (%) | C-peptide | *B*<sub>24</sub> | Δ*B* | free | *B*<sub>24</sub> | free | *B*<sub>24</sub> | free |
|---|---|---|---|---|---|---|---|---|
| 90 | 0.90 | 57.4 | +28.1 | 100% | 58.2 | 100% | 32.8 | 95% |
| 70 | 0.65 | 46.4 | +22.4 | 100% | 47.1 | 100% | 26.3 | 75% |
| 55 | 0.50 | 37.7 | +17.9 | 100% | 38.4 | 100% | 21.2 | 47% |
| 40 | 0.32 | 28.5 | +13.1 | 85% | 29.0 | 85% | 15.9 | 0% |
| 25 | 0.22 | 18.6 | +8.1 | 0% | 19.0 | 0% | 10.2 | 0% |
| 80 | 0.35 | 52.0 | +25.3 | 78% | 52.8 | 82% | 29.6 | 0% |
| 35 | 0.50 | 25.3 | +11.4 | 100% | 25.8 | 100% | 14.0 | 48% |
| untreated control, *B*<sub>0</sub> = 55%: |  | 19.8 | — | 37% |  |  |  |  |

**Table 5:** Cassette composition sweep, anti-DEC-205 configuration. Human module read at Month 24 (60 draws per arm, control 45% free); NOD module read at Week 30 (control 3% free). *c* is the covered share of the effector repertoire and *f* = *c n*^−^*^γ^* the Treg-induction amplitude. Model output.

|  |  |  | Human, Month 24 |  | NOD, Week 30 |
| Cassette | *c* | *γ* | *f* | free | free |
|---|---|---|---|---|---|
| Insulin/proinsulin only | 0.50 | 0 / 0.5 / 1 | 0.500 | 18% | 0% |
| Insulin + GAD65 | 0.70 | 0 | 0.700 | 62% | 3% |
|  |  | 0.5 | 0.495 | 35% | 0% |
|  |  | 1 | 0.350 | 13% | 0% |
| Insulin + GAD65 + IGRP | 0.85 | 0 | 0.850 | 95% | 30% |
|  |  | 0.5 | 0.491 | 45% | 0% |
|  |  | 1 | 0.283 | 12% | 0% |
| IGRP only (control) | 0.15 | 0 / 0.5 / 1 | 0.150 | 3% | 0% |

This beta-cell-mass ranking does not generalise to the two-compartment model (Appendix C): *k_kill_* leads (*S*_1_ = 0.504, *S_T_* = 0.560), ahead of *α_LNP_* (0.287/0.363). Carrier adjuvanticity still dominates peak pDLN IL-6 (*S*_1_ = 0.922) and islet *R_I_/E_I_* (*S*_1_ = 0.678). Thus control of the inflammatory gate is consistent across structures, but control of beta-cell preservation is not. These are NOD parameter sweeps, not experimentally validated rankings.

In the well-mixed model, Week-30 beta-cell mass has PRCC *−*0.95 with *α_LNP_* , +0.68 with *η_rec_*, *−*0.73 with *k_kill_*, +0.55 with *k_reg_*, +0.47 with *ψ* and +0.46 with *µ_RE_*. Peak IL-6 has PRCC +0.99 with *α_LNP_* and *−*0.82 with *η_rec_*. For two-compartment beta-cell mass, *k_kill_* has the strongest absolute PRCC (*−*0.946), ahead of *α_LNP_* (*−*0.892; Table C.2).

### 3.9. The receptor ranking is an input, not a finding (well-mixed model)

Figure 12 reports the swap test. Assigning the anti-DEC-205 arm the anti-DCIR2 triple reproduces the anti-DCIR2 result exactly (77.8%, *R* = 28.1, IL-6 0.153), and assigning the anti-DCIR2 arm the anti-DEC-205 triple reproduces the anti-DEC-205 result exactly (77.0%, *R* = 27.0, IL-6 0.174). The labels carry no information.

**Figure 12:**
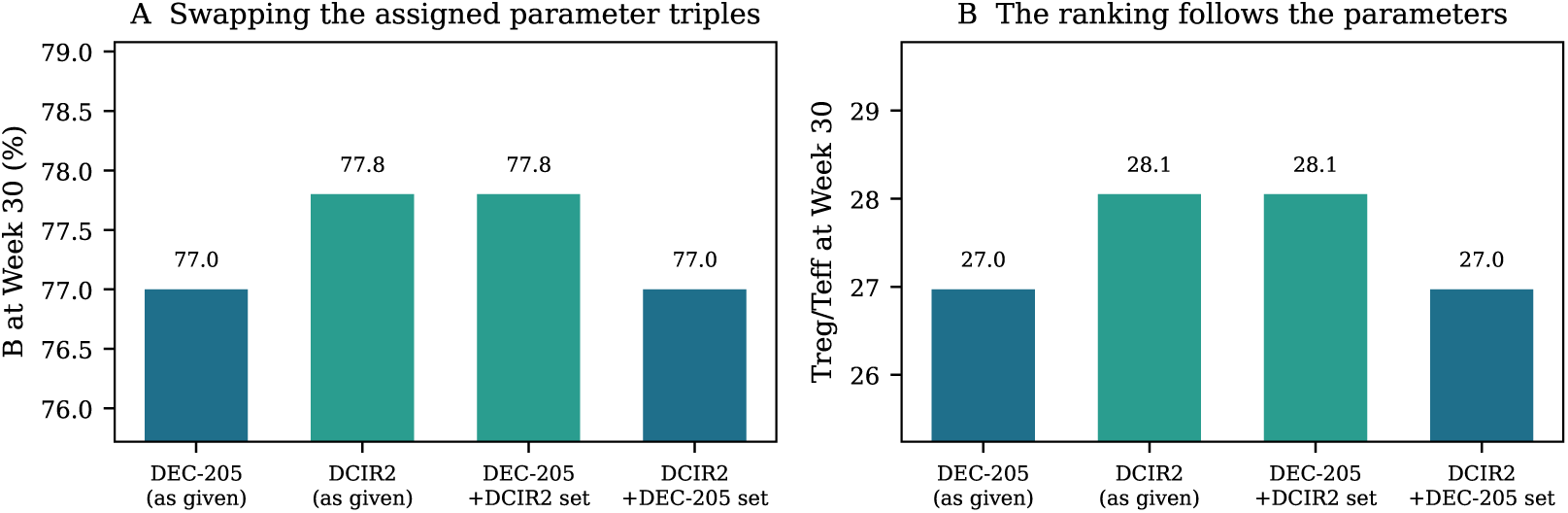
Well-mixed model. Receptor-swap null test. Each arm was re-run with the other arm’s parameter triple, label unchanged. A, Week-30 beta-cell mass; B, Week-30 *T*_reg_*/T*_eff_ . Outcomes follow the parameters, not the receptor names. Model output.

### 3.10. The prediction, and how it could fail

Everything above reduces to one inequality that an experiment can test. The STOP condition is that peak post-dose IL-6 stays below the half-saturation *K*_IL6_ of the DC maturation switch; substituting the model’s constants gives Equation (12), an admissible carrier adjuvanticity of 27.7% at 35% receptor efficiency, 34.7% at 86% and 37.2% at 100% (Section 2.9).

To state this in units an experimenter can measure, the IL-6 index has to be anchored. We adopt the simplest anchoring and label it an assumption: one index unit is one fold-change of IL-6 over the pre-dose baseline. Then *K*_IL6_ = 0.55 corresponds to a peak rise of 1.55× baseline, and the prediction is:

A receptor-directed m1Ψ-mRNA-LNP formulation whose peak serum IL-6 after the first dose stays below 1.55× the pre-dose baseline should maintain durable antigen-specific tolerance in NOD mice; a formulation that exceeds this and produces durable tolerance refutes the model.

The assay is a first-dose serum IL-6 series: bleed at 0, 2, 4 and 6 hours after dose 1 and after dose 5, quantify by multiplex ELISA, and take the maximum fold-change over the animal’s own baseline. The fifth-dose series matters as much as the first, because the model’s gate responds to peak IL-6 per dose and a formulation that is quiet once may not stay quiet.

The falsification criterion is deliberately one-sided. A formulation above 1.55× that fails to tolerise is consistent with the model and adds nothing; a formulation above 1.55× that tolerises cleanly falsifies it, and would mean the maturation switch is less sensitive in vivo than the model assumes. A formulation below 1.55× that fails does not falsify the model either, because failure could come from any of the mechanisms the model omits (protein corona, anti-Fab immunity, poor translation). This asymmetry is a weakness of the prediction and we state it rather than hiding it: the model is easier to refute than to confirm.

### 3.11. Who to treat: the entry-state plane

The configuration throughout this section is the low-adjuvanticity, high-efficiency receptor triple (*α*_LNP_ = 0.11, *η*_rec_ = 0.86) in the two-compartment human module. That is not the broad-expression-risk human arm of Table 2 (*α* = 0.72, *η* = 0.42), which trips the gate; the two arms share a name and differ in three parameters, and no result here should be read across from one to the other.

A model that says which formulation to build is only half a design tool; the other half is which patient to give it to. We therefore ran the calibrated human module across a grid of entry states: functional beta-cell mass at entry from 20% to 100% of normal, crossed with stimulated C-peptide at entry from 0.2 to 1.0 pmol/mL, holding every parameter at its fitted value. Entry mass and entry C-peptide are not the same axis. The model ties them through a per-cell secretory capacity *s*, with C-peptide(*t*) = *s B*(*t*)*/*100 pmol/mL, so a participant can enter with preserved mass and poor function, or with reduced mass and compensatory hypersecretion. Dynamics depend on mass alone; *s* enters through the endpoint, which is the trial endpoint of C-peptide below 0.20 pmol/mL. Every arm was run at every entry state with the same parameter draws.

Three things come out of the sweep, and only the first is the one we expected. The absolute benefit of treatment is set by entry mass and falls steeply with it: +28.1 percentage points of mass at 90% entry mass, +17.9 at 55%, +8.1 at 25%. The relative benefit is almost entry-invariant, running from 1.96× at 90% to 1.76× at 25%. A trial that reports a ratio therefore sees a treatment that works equally well everywhere, while the same trial reporting an absolute change sees a treatment whose value collapses as mass falls. Which of the two a trial pre-specifies is not a statistical nicety; it decides the answer.

The endpoint-free advantage peaks in the middle of the plane rather than at the top. At 90% entry mass the control is already 87% free at Month 24, so there is little headroom to demonstrate. At 40% entry mass the control is 0% free and the treated arm is 85% free, an advantage of 85 points. At 25% entry mass both arms are at zero and the advantage disappears (Figure 13B).

**Figure 13:**
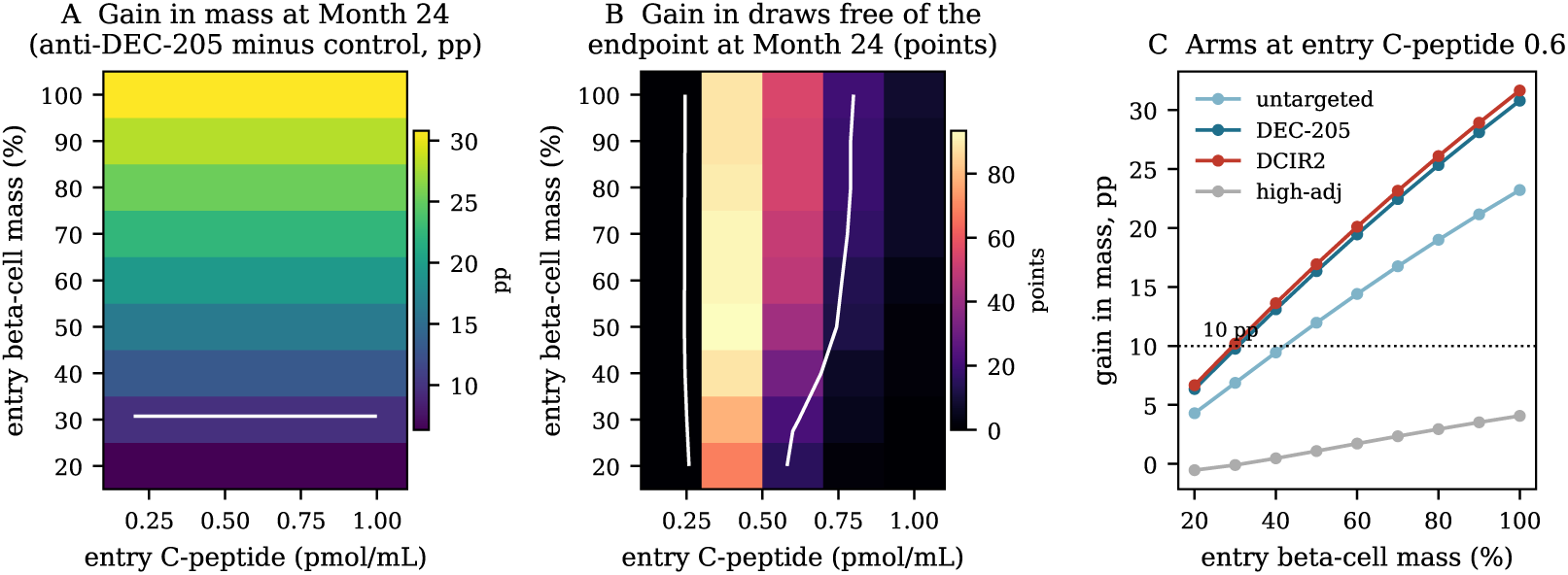
Two-compartment human module, anti-DEC-205 configuration *α* = 0.11, *η* = 0.86. Entry-state sweep, human module at fitted parameters. A, gain in modelled beta-cell mass at Month 24 for anti-DEC-205 over the untreated control (percentage points) across entry beta-cell mass and entry stimulated C-peptide; the white contour is a 10-point gain. B, gain in the fraction of draws free of the C-peptide endpoint (percentage points); the white contour is 20 points. C, gain in mass against entry mass for each arm at an entry C-peptide of 0.6 pmol/mL; the dotted line is the 10-point criterion used in the text. Model output.

**Figure 14:**
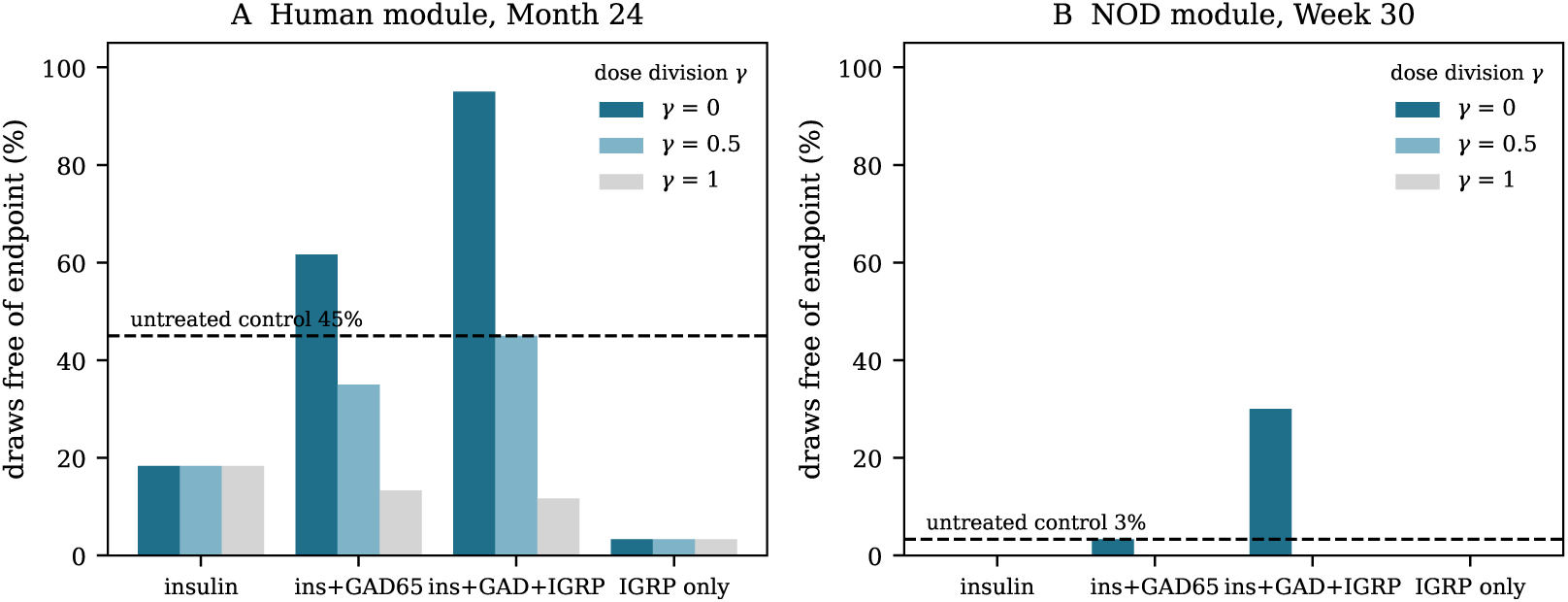
Two-compartment human module, anti-DEC-205 configuration *α* = 0.11, *η* = 0.86. Cassette composition sweep under the anti-DEC-205 configuration. Bars are the fraction of parameter draws free of the endpoint at the end of the read-out window, for three settings of the dose-division exponent *γ*; the dashed line is the untreated control. A, human module at Month 24. B, NOD module at Week 30. Model output.

Entry C-peptide, not entry mass, decides who is at risk of the endpoint. The discordant state with 80% mass and 0.35 pmol/mL has a control that is 0% free despite intact mass, and it is the state with the largest endpoint advantage (+78 points). The opposite discordance, 35% mass with 0.50 pmol/mL, is 47% free untreated. If the model is right, entry mass and entry C-peptide should both be collected at screening and used as separate axes, not as substitutes.

We can put a number on where treatment stops being worth giving, and it is a criterion we choose rather than one the model derives. Taking an absolute gain below 10 percentage points of mass at Month 24 as the threshold, the boundary runs near 30% entry mass across the C-peptide range (Figure 13C). Below that line the treated arm is still better than the control, but by less than a trial of conventional size could show. The high-adjuvanticity arm never crosses the threshold at any entry state, which is the same conclusion as Section 3.5 reached from the other direction: no patient selection rescues a carrier that is over the adjuvanticity boundary.

### 3.12. What goes in the cassette

The cassette is the second design variable the model can address. Four compositions were compared under the anti-DEC-205 configuration (*α*_LNP_ = 0.11, *η*_rec_ = 0.86, again the favourable triple rather than the broad-expression-risk arm of Table 2): insulin/proinsulin alone, insulin with GAD65, insulin with GAD65 and IGRP, and an IGRP-only control. Two assumptions carry the comparison and both are stated rather than fitted. First, each antigen is assigned the share of the pathogenic effector repertoire it is assumed to account for (insulin 0.50, GAD65 0.20, IGRP 0.15, with 0.15 unencoded), following the NOD antigen hierarchy in which insulin is dominant and IGRP-only tolerisation depletes IGRP-reactive clones without stopping progression. Second, at fixed total mRNA dose, a cassette of *n* antigens expresses each at 1*/n*, so the Treg-induction amplitude is *c n*^−^*^γ^* where *c* is the covered share; *γ* = 0 assumes induction is additive in antigen load and *γ* = 1 assumes it divides with the number of antigens. The uncovered share of the effector pool is suppressed only at the pre-treatment regulatory tone and receives damage-driven priming with an epitope-spreading gain, which we set to 2 and also run at 0.

The result is a conditional, and the condition is the interesting part. With additive Treg induction (*γ* = 0) breadth wins outright: 95% of draws free at Month 24 against 45% in the control, 62% for two antigens and 18% for insulin alone. With linear dose division (*γ* = 1) the ordering inverts and the three-antigen cassette is the worst of the three multi-antigen options at 12%, because the per-antigen dose, not the breadth, has become the limiting factor. At *γ* = 0.5 the three-antigen cassette is a wash against the control (45% against 45%). Breadth is therefore not free: it buys coverage of the effector repertoire and pays for it in per-antigen expression, and which term dominates is an empirical question about mRNA dose-response that the model cannot settle.

Two conclusions are robust to the assumption. IGRP-only is worse than the untreated control under every setting (3% against 45%), which reproduces in the model the transgenic observation that tolerising against IGRP alone does not stop progression. And insulin monotherapy, the composition that was actually tested in POInT, is at best a wash and at worst actively harmful: 18% free against 45% in the control with the spreading gain at 2, and 62% against 50% with the gain at 0. The sign of that comparison depends on the spreading assumption; the absence of a clear benefit does not. This is the model’s version of the clinical result, and it is the strongest argument in the paper for a multi-antigen cassette over the monotherapy that has already been tested.

In the NOD module the same sweep collapses: only the three-antigen cassette at *γ* = 0 clears the control at all (30% against 3%), and every other composition is at zero. The mouse module is uncalibrated, so this is a consistency check rather than a result, but the direction matches the human module wherever the human module gives a signal.

## 4. Discussion

### 4.1. What the model supports

In this framework, antigen-specific tolerance is conditional on carrier adjuvanticity remaining below a boundary that rises with receptor delivery efficiency. Below it, increased receptor-directed delivery modestly helps. Above it, the mature DC pool is fed by *φ*Ψ and *u*(1 *− η_rec_*)*α_LNP_* , tolerogenic input to Tregs falls, and killing accelerates. This qualitative switch is encoded in the equations, not independently established by the simulations.

The sensitivity ranking for beta-cell mass is structure-dependent. In the well-mixed NOD model, *α_LNP_* leads (*S*_1_ = 0.688); in the two-compartment model, *k_kill_* leads (*S*_1_*/S_T_* = 0.504*/*0.560), ahead of *α_LNP_* (0.287/0.363). Adjuvanticity still leads peak IL-6 (0.922 first-order) and islet *R_I_/E_I_* (0.678). The inflammatory gate therefore does not establish that carrier design dominates beta-cell preservation; the uncalibrated murine killing rate also matters (Appendix C).

For experimental design, the relevant measurement is carrier IL-6 induction per unit of antigen delivered to the target DC subset, not bulk IL-6 induction in an untargeted biodistribution assay. The boundary depends on *η_rec_*, so an untargeted assay does not by itself determine the margin for a targeted formulation.

### 4.2. What the model does not support

Three tempting readings of the results are not supported by this model.

#### The receptor ranking

In the swap test (Figure 12) the ranking of the two receptors is exactly the assigned parameter triple, (*α, η, ψ*) = (0.10, 0.92, 1.08) for anti-DCIR2 against (0.11, 0.86, 1.00) for anti-DEC-205, and it travels with the triple when the triples are exchanged. The model contains no cDC2-specific mechanism.

A defensible version of the DCIR2 claim would require either a receptor-specific kinetic term with an independent measurement behind it, or an explicit statement that the difference is an assumption being propagated. The comparative literature does support the biological plausibility of DCIR2-directed tolerance [5, 19], but plausibility is not what a model adds.

#### The survival percentages

The percentages of diabetes-free draws in Table 2 are not survival probabilities. With four nuisance parameters sampled and no stochastic mechanism, a percentage of draws is a statement about the sampled parameter box, not about the risk to an individual.

#### The adjuvanticity threshold

There is no single threshold. The boundary is a curve running from about 25% to 38% with *η_rec_*, with a median of 31.2% and a 90% interval of 27.5–37.5% under parameter uncertainty. Equation (12) explains why no single value could be right: the boundary is *K_IL_*_6_*/*[*k_adj_P* (*a − bη_rec_*)], where *P* is the peak of the IL-6 response to a unit drive over the dosing schedule, so it depends on four constants, the schedule and one design variable.

### 4.3. Why a structural threshold is still worth reporting

It would be easy to conclude from the above that the whole exercise is circular. It is not, and the distinction matters for how the result should be used.

A structural threshold is not a discovery, but it is a design constraint, in the same way that a mass balance is not a discovery but still tells an engineer which tank overflows. The model says: if the maturation switch has a half-saturation at *K_IL_*_6_, if IL-6 clears at *δ_C_*, and if the carrier produces IL-6 at *k_adj_α_LNP_* per dose, then the admissible *α_LNP_* is set by Equation (12). Every one of those four quantities is measurable in a dish or in a mouse, and none of them is currently measured for the formulations in question. The value of the calculation is that it converts a vague worry (the carrier may be too reactogenic) into a specific experimental target (measure *k_adj_/δ_C_* for this lipid and compare it with *K_IL_*_6_). That is a legitimate contribution from an *in silico* model, though a modest one.

### 4.4. Human translation and the CLEC9A paradox

Human DEC-205 is broadly expressed on B cells, monocytes and several DC subsets, so cDC1 selectivity is diluted; CLEC9A and XCR1 are restricted to CD141^+^ cDC1s [25, 26]. CLEC9A is also the receptor that senses exposed F-actin on dead cells and routes cargo into cross-presentation, a property exploited in oncology vaccines [25]. Using it for tolerance is therefore a bet that cross-presentation can be converted into deletion or anergy rather than immunity.

In this model the bet is decided entirely by the gate, not by the receptor: the CLEC9A/XCR1 arm sits at *α*_LNP_ = 0.14 and stays endpoint-free, while the high-adjuvanticity human DEC-205 arm at 0.72 fails in almost every draw. That is a restatement of the same structural point and should not be read as evidence about CLEC9A. What the human module does add is a quantitative statement of the price of getting the carrier wrong: in the model, moving from *α*_LNP_ = 0.14 to 0.72 at high receptor efficiency converts a 100% endpoint-free arm into a 6% one.

Three checkpoints follow, and they are experimental rather than computational. Primary human CD141^+^ cDC1 delivery with measured IL-6 and CD80/CD86/CD40 induction; HLA-aware processing of the cassette (HLA-DQ8 for insulin B:9–23, HLA-DR4 for GAD65 residues 555–567, HLA-A*02:01 for IGRP_265*−*273_) in HLA-transgenic NOD mice [3, 23, 24]; and treatment-free preservation of stimulated C-peptide at or above 0.20 nmol/L [8, 9].

### 4.5. Position against current therapies

Table 6 places the modelled platform against approved and late-stage modalities. The comparison is qualitative: the model does not estimate effect sizes for any therapy, and the teplizumab and baricitinib rows in Table 2 exist only to check that the human module can produce the qualitative shape of a clinical effect.

**Table 6:**
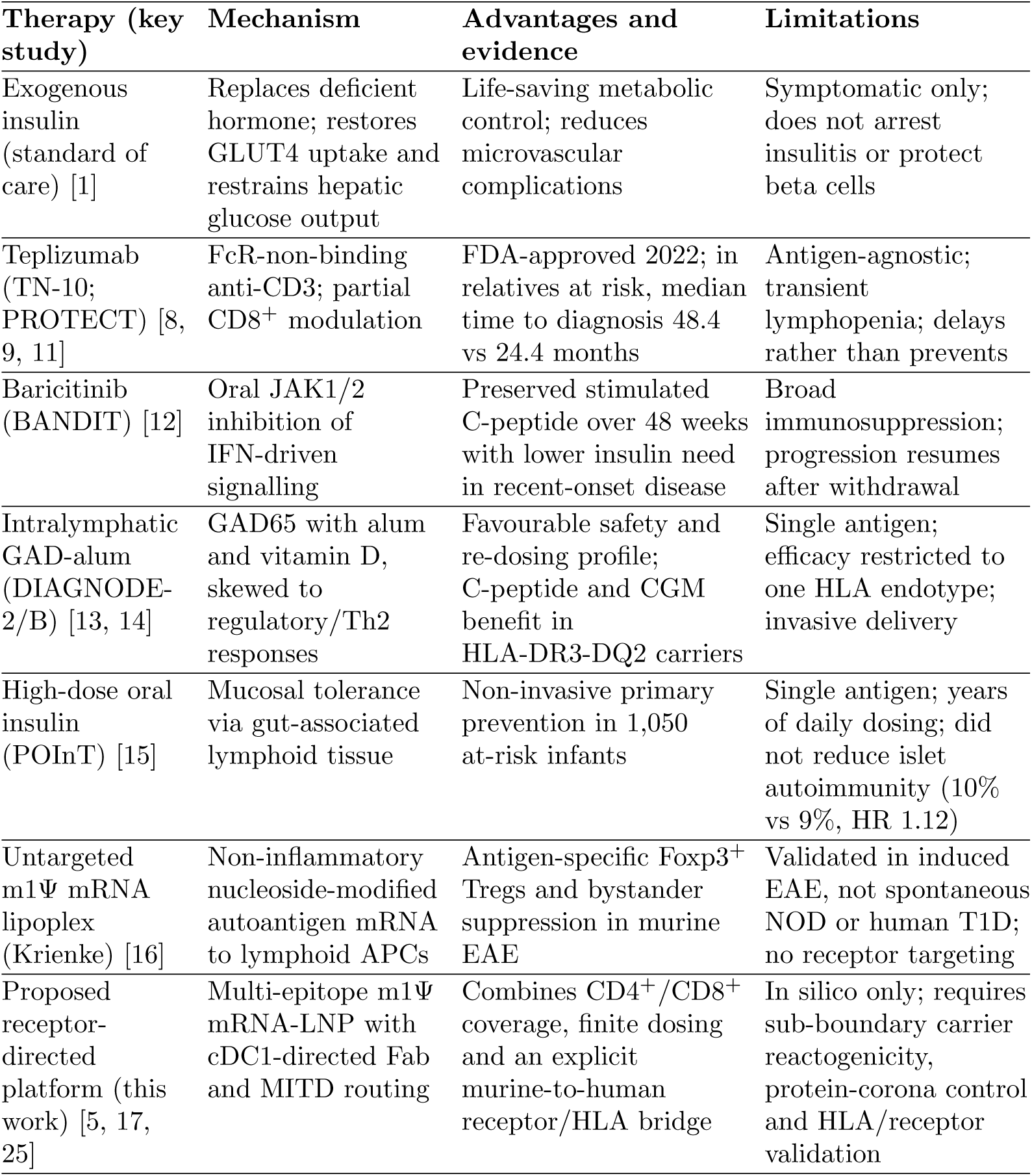
Comparative landscape of standard care, clinical immunotherapies and emerging tolerogenic platforms. Statements about trials are from the cited reports; the last row is a model-based hypothesis.

The gap the platform addresses is real: teplizumab and baricitinib act on pathways shared by protective and pathogenic T cells, while single-antigen vaccines lose traction against HLA diversity and epitope spreading [21, 15]. Whether a receptor-directed multi-epitope mRNA-LNP closes that gap is not something this model can establish.

### 4.6. Primary prevention: what would have to be true

The same construct given before autoantibodies appear is a different proposition, and the honest record is that no version of it has yet worked in humans. Primary prevention is the most attractive theoretical route, because it treats the immune system before the autoreactive repertoire is fixed. POInT gave daily high-dose oral insulin to 1,050 infants carrying a greater than 10% genetic risk and did not reduce the development of islet autoimmunity: 10% versus 9% reached the primary outcome (hazard ratio 1.12, 95% CI 0.76-1.67, *P* = 0.57) [15]. Intralymphatic GAD-alum produced modest and subgroup-restricted effects, largely confined to HLA-DR3-DQ2 carriers [13, 14]. Teplizumab delays progression in people who are already autoantibody-positive but does not prevent it [8, 9].

Three things would have to exist before a tolerogenic vaccine given before priming could work, and only one of them is something this model can speak to.

First, a biomarker that identifies who will convert, well enough to justify treating many who will not. POInT screened 241,977 newborns, found 2,750 with elevated genetic risk and enrolled 1,050, which is a fair measure of how many must be treated per case prevented [15].

Second, an antigen that is genuinely the initiating one. The proinsulin-first hierarchy is well supported in NOD mice [2], but human endotypes differ by HLA [3], and POInT tested the insulin-only hypothesis directly in the prevention setting and did not reduce autoimmunity [15].

Third, a carrier with near-zero reactogenicity. A prevention setting has no tolerance for reactogenicity at all: a vaccine given to healthy children must not accelerate the process it is meant to prevent, and in this model the supra-threshold arms do exactly that.

The third requirement is the one this paper constrains. The prediction in Section 3.10 applies unchanged to prevention: peak post-dose IL-6 below 1.55× baseline. If a carrier meets that, the carrier is not the obstacle and the remaining obstacles are the biomarker and the antigen. If it does not, no amount of antigen design rescues the approach. We make no claim that this construct would prevent type 1 diabetes; the model says only that a carrier meeting that criterion would not be the reason it failed.

## 5. Limitations

**1. No experimental validation.** Every number in this paper is model output. No mouse was dosed, no cell was transfected, no cytokine was measured. Nothing here should be cited as evidence that any formulation works.
**2. Calibration is partial, and the murine module is uncalibrated.** The human module was fitted to two TN-10 summary statistics (the two median times to diagnosis) and to nothing else. Both were fitted, so there are zero residual degrees of freedom and no held-out check from TN-10 itself; the fit is an interpolation, and the 95% region is a likelihood region on a two-dimensional grid, not a confidence statement about biology. The PROTECT and BANDIT comparisons are qualitative and are not fits. No parameter was fitted to C-peptide trajectories, to NOD incidence or to any mechanistic measurement, so the structure of the equations is still untested. The murine module is not fitted at all: we could not retrieve a numeric NOD/ShiLtJ cumulative-incidence-by-age table from any source we are able to cite, and we declined to substitute a remembered value. The murine arms are therefore parameterised by hand, and the Week-30 numbers in Table 2 carry no information beyond their ordering.
**3. The threshold is structural.** Equation (12) shows that the boundary is a ratio of model constants. It would move if *K_IL_*_6_, *δ_C_*, *k_adj_* or the dosing profile changed. It is not a measured biological constant and should not be quoted as one.
**4. The receptor comparison is assumed.** There is no receptor-specific mechanism in the model. The DEC-205/DCIR2 contrast is a contrast between three assigned numbers, as the swap test demonstrates. The same applies, more weakly, to the CLEC9A/XCR1 arm, which differs from the human DEC-205 arm in *α*, *η* and *ψ* but not in biology.
**5. Two empirical constants with no derivation.** The coefficients 1.45 and 0.50 inside the adjuvanticity term, and the coefficients 1.95, 3.80 and 0.85 in the DC equations, are not derived from data. They set the scale of the boundary and are the weakest link in the chain from Equation (2) to Equation (12).
**6. The two sweeps are assumptions with numbers attached.** The cassette comparison rests on antigen weights (insulin 0.50, GAD65 0.20, IGRP 0.15, unencoded 0.15), a dose-division exponent *γ*, and an epitope-spreading gain of 2; the ordering of compositions changes sign between *γ* = 0 and *γ* = 1, so the model ranks cassettes only conditionally. The entry-state sweep treats per-cell secretory capacity as constant over time, which ignores functional loss out of proportion to mass; where the two are discordant, that is the case the model handles least well. The 10-point and 20-point criteria used to define worth treating are choices, not estimates.
**7. The human module is an extrapolation.** It reuses the murine equation structure with different parameter values, and its two clinical comparator arms use hand-set pharmacodynamic modifiers. Agreement in direction with TN-10 and BANDIT is a consistency check on the modifier curves, not a validation of the model.
**8. The cohort is a parameter sample.** One hundred draws of four nuisance parameters, with no stochastic extinction and no inter-animal variation in the parameters that set the phenotype. Percentages of draws are not probabilities of clinical benefit.
**9. Structural simplifications and unfitted transport rates.** The two-compartment model resolves only the pancreatic lymph node and the islet, each well mixed. It assumes uniform translation across transfected APCs, assumes no anti-Fab humoral response over the dosing window, ignores serum protein-corona effects on Fab targeting, ignores dose-dependent TNF-*α* and IL-1*β* kinetics, and reduces each compartment’s IL-6 to a single scalar. Exchange between the compartments is first-order transport: *k_mig_*, *k_traf_* , *k_ret_* and the Treg trafficking rates were chosen to be plausible, not measured and not fitted. They set the magnitude of the two-compartment effect; the direction follows from where the drug acts. Each could change the boundary by more than the parameter uncertainty we propagated.
**10. Sensitivity analysis scope.** Eight parameters were varied; others (including *µ_ER_*, *δ_E_*, *p_E_*, *k_deb_*, *θ* and the dosing width) were held fixed. Sobol*^′^* indices with *N* = 128 carry sampling error of roughly *±*0.05 on the dominant parameter and larger error on the small ones.
**11. The IL-6 anchoring is an assumption.** The prediction converts an abstract index into a fold-change by assuming one index unit equals one fold-change over baseline. A different anchoring moves the 1.55*×* number proportionally.

## 6. Conclusion

A two-compartment model of receptor-directed m1Ψ-mRNA-LNP tolerance was built, calibrated to the TN-10 trial’s median times to diagnosis, and compared with its own well-mixed predecessor. Three things came out of it.

Calibration works where the data are rich enough to constrain it and fails where they are not: the human module reproduces the two trial medians to within a month, with a killing rate of 0.140 month^−1^ and a teplizumab amplitude of 0.800, but it cannot be checked against the trial’s extended follow-up at a fixed time, because the published figures are crude proportions over heterogeneous follow-up rather than survival estimates at a common horizon. Structurally the model has no waning mechanism, so it can only separate the arms almost completely or not at all; that is a limitation of the equations, and it is stated as one rather than quantified against data that do not support the comparison.

Structure matters more than we expected. Separating the draining lymph node from the islet removes most of the well-mixed model’s optimism: the same formulation that preserved 77% of beta-cell mass in one pool preserves 29% across two, and the adjuvanticity boundary falls from 25-38% to 20-30%. Regulatory dominance turns out to be local, with the islet sitting below unity while the lymph node sits above it.

The model’s usable output is one inequality: peak post-dose IL-6 below the half-saturation of the dendritic-cell maturation switch, which in the model’s own units is 0.55 index units or 1.55× baseline, and which an ELISA on a first-dose serum series can test. Two sweeps extend the model from a statement about carriers to a statement about trial design. The entry-state plane says that absolute benefit is set by entry beta-cell mass and falls steeply with it while the relative benefit stays nearly constant, so a trial that pre-specifies a ratio and a trial that pre-specifies an absolute change will reach different conclusions from the same data; and it says that the largest endpoint advantage sits at intermediate entry states, where the untreated control is still at risk. The cassette sweep says that breadth buys coverage of the effector repertoire and pays for it in per-antigen expression, that insulin monotherapy is never better than a wash, and that an IGRP-only cassette is worse than nothing. Both rules are conditional on assumptions the model states rather than fits, and both are the kind of claim a single well-designed animal experiment could break.

If the IL-6 number survives contact with an animal, the model has earned the right to be used for carrier screening. If it does not, the model is wrong in a way that one experiment can show.

## Declarations

### Author contributions

A.S. designed the model, wrote the code, ran the analysis and wrote the manuscript. M.S. contributed to conceptualization and methodology and to writing (review and editing). Both authors read and approved the final manuscript.

### Ethics

Not applicable. No human participants, human tissue or animals were involved; the "mice" in this paper are parameter sets.

### Data and code availability

The model is a single Python file, `t1d_model.py`, which regenerates every table and every data figure in this paper; figures 1–3 are conceptual schematics and are not model output. The file is provided as supplementary material and deposited in Harvard Dataverse (doi:10.7910/DVN/QRGE72). No datasets were generated or analysed: the published summary statistics used for calibration are listed with their sources in the supplementary calibration file.

### Reporting standard

This is an in silico study. No result reported here is an experimental measurement.

### Declaration of generative AI and AI-assisted technologies in the manuscript preparation process

An AI assistant (Instinct) was used in the preparation of this work: to implement the model in Python from the authors’ specification, to run the simulations and generate the data figures and tables, to redraw Figures 1–3 as vector schematics, and to draft and edit the manuscript text. It did not choose the model structure, the parameter values, the analyses or the interpretation; those were specified by the authors, and every statement in this article reporting hypotheses, results, conclusions, limitations and implications is the authors’ own. The validity of the tool’s output was checked as follows: every number reported in the text was regenerated from the deposited code and compared with its printed output and result files; every figure was checked against the data that produced it; every reference was checked against the published record, including the trial values used for calibration and the peptide sequences in Table 1. The authors reviewed and edited all content and take full responsibility for the integrity and accuracy of the work. No AI system is an author.

## Appendix A. Supplementary material

### S1. Parameter values

#### S2. Code

`t1d_model.py` is a single file that implements both models, the arm sweeps, the design plane, the uncertainty propagation, the Sobol*^′^*/PRCC analysis of both models, the swap test, the entry-state and cassette sweeps, the closed-form boundary and every figure builder. It writes all tables as CSV and all data figures as PDF, and is deposited in Harvard Dataverse (Data and code availability). Figures 1–3 are conceptual schematics drawn outside the code and are not generated by it.

**S3. Further appendices.** Appendix B gives the two-compartment equations and transport values; Appendix C gives its sensitivity analysis.

**Table A.7:** Complete parameter set as implemented. The values are the nominal (pre-fit) values every run starts from. Two of them are subsequently fitted and are not used at the nominal value in the calibrated human module: *k_kill_* (0.124 here, fitted 0.140 month*^−^*^1^ with 95% region 0.120–0.160) and *κ_tep_* (0.78 here, fitted 0.800, region 0.575–0.950); see Section 3.2. No other value is fitted to a published dataset. The transport parameters of the two-compartment model are in Table B.1.

| **Symbol** | **Meaning** | **NOD** | **Human** |
|---|---|---|---|
| *d<sub>il</sub>*<sub>6</sub> = *δ<sub>C</sub>* | IL-6 clearance | 1.10 /wk | 1.05 /mo |
| *μ<sub>D</sub>* | DC turnover | 0.45 | 0.42 |
| *k<sub>deb</sub>* | lysis-driven DC maturation | 0.055 | 0.035 |
| *s<sub>R</sub>* | basal Treg input | 0.065 | 0.055 |
| *m<sub>R</sub>*, *k<sub>m</sub>* | Treg autocrine expansion, half-saturation | 0.58, 1.48 | 0.36, 1.38 |
| *p<sub>R</sub>* | tolerogenic-DC-driven Treg expansion | 0.85 | 0.68 |
| *δ<sub>R</sub>* | Treg turnover | 0.18 | 0.16 |
| *μ<sub>ER</sub>* | effector-mediated Treg loss | 0.24 | 0.16 |
| *s<sub>E</sub>* | basal effector input | 0.19 | 0.16 |
| *p<sub>E</sub>* | mature-DC-driven effector expansion | 0.95 | 0.95 |
| *δ<sub>E</sub>* | effector clearance | 0.22 | 0.20 |
| *μ<sub>RE</sub>* | Treg-mediated effector suppression | 0.24 | 0.18 |
| *r<sub>B</sub>* | beta-cell regeneration | 0.015 | 0.005 |
| *k<sub>kill</sub>* | maximal cytolytic rate | 0.265 | 0.124 |
| *k<sub>E</sub>* | effector half-saturation for killing | 0.78 | 0.75 |
| *k<sub>reg</sub>* | Treg protection factor | 1.65 | 3.60 |
| *w* | dose pulse width | 0.85 wk | 0.95 mo |
| *u<sub>gain</sub>* | dose gain | 2.30 | 2.18 |
| *t<sub>on</sub>*, *τ* | onset ramp midpoint and width | 10.0, 2.5 | 1.5, 3.0 |
| *b*<sub>0</sub> | baseline beta-cell mass / C-peptide | 95.0 | 55.0 |
| *r*<sub>0</sub>, *e*<sub>0</sub> | initial Treg, effector | 0.25, 0.65 | 0.35, 0.62 |

## Appendix B. Two-compartment equations

The two-compartment model has eleven states: for each compartment *X ∈ {L, I}* (pancreatic draining lymph node and islet) the IL-6 index *C_X_*, the steady-state tolerogenic DC pool *D_t,X_*, the mature DC pool *D_m,X_*, antigen-specific Tregs *R_X_* and autoreactive effectors *E_X_*, plus functional beta-cell mass *B*. Notation follows Equations (1)–(11); *u*(*t*) is the dosing profile including the dose gain, Ψ(*t*) = *u*(*t*) *ψ* (0.45 + 0.55 *η_rec_*), 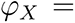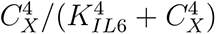, and Δ is the killing flux of Equation (10) evaluated with the islet quantities. Glucose *G* is the algebraic quasi-steady state of Equation (1). Initial conditions are (*C_L_, D_t,L_, D_m,L_, R_L_, E_L_*) = (0.04, 0.05, 0.08*, r*_0_*, e*_0_), (*C_I_, D_t,I_, D_m,I_, R_I_, E_I_*) = (0.04, 0.03, 0.05, 0.6 *r*_0_, 0.4 *e*_0_) and *B* = *b*_0_.

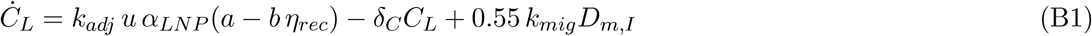

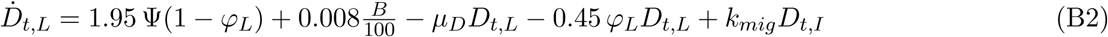

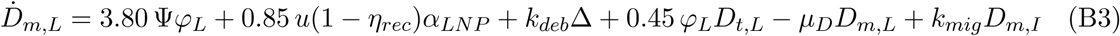

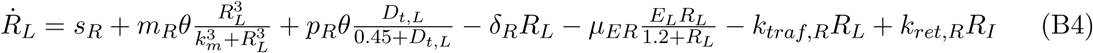

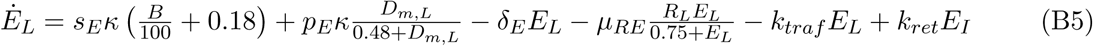

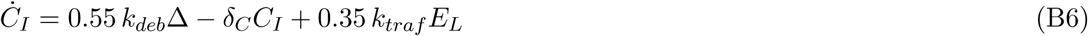

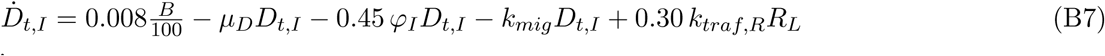

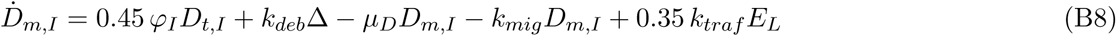

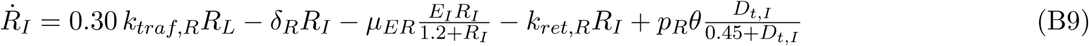

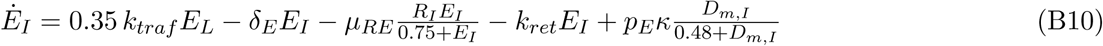

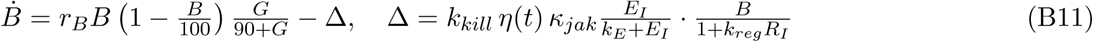

The cross-type source terms are phenomenological couplings, not conversion or transport of one cell type into another. In (B1), 0.55*k_mig_D_m,I_* drives pDLN inflammation in proportion to mature-DC migration. In (B6) and (B8), 0.35*k_traf_ E_L_* drives islet inflammation and mature-DC licensing in proportion to effector influx; in (B7), 0.30*k_traf,R_R_L_* supports the local tolerogenic-DC pool in proportion to Treg influx. The same expressions in (B9)–(B10) are reduced T-cell entry terms. The 0.55 multiplying damage in (B6) is a separate damage-to-inflammation gain.

These hand-set gains act on normalised indices; they are not all barrier-crossing fractions, and the system is not a cell- or antigen-conserving balance (Section 5, item 9).

The 0.008*B/*100 inputs represent basal beta-cell-mass-linked DC support in each compartment, whereas *k_deb_*Δ represents damage-linked DC stimulation in both. These local inputs are added independently of islet-to-pDLN DC migration. There is no tracked antigen pool or partition of debris between routes, so overlap and double counting of antigenic drive cannot be excluded. They are empirical forcing terms, not independently quantified antigen fluxes. Resolving that ambiguity would require a different model and new simulations. The modifier *κ* is *κ_CD_*_3_(*t*) in the teplizumab arm and 1 otherwise; *κ_jak_* is the baricitinib modifier (1 otherwise). Other parameters are in Table A.7.

**Table B.1:** Transport parameters of the two-compartment model (all unfitted; same time unit as the module, weeks for NOD and months for human).

| Symbol | Meaning | NOD | Human |
|---|---|---|---|
| *k<sub>mig</sub>* | DC migration, islet to pDLN | 0.35 | 0.30 |
| *k<sub>traf</sub>* | effector trafficking, pDLN to islet | 0.90 | 0.70 |
| *k<sub>ret</sub>* | effector return, islet to pDLN | 0.25 | 0.20 |
| *k<sub>traf,R</sub>* | Treg trafficking, pDLN to islet | 0.55 | 0.45 |
| *k<sub>ret,R</sub>* | Treg return, islet to pDLN | 0.30 | 0.25 |

## Appendix C. Global sensitivity analysis of the two-compartment model

The analysis of Section 2.6 was repeated on the two-compartment model with the same eight parameters, the same ranges, the same Saltelli–Jansen Sobol*^′^* estimators (*N* = 128 base samples, 1280 runs per output), the same scrambled Sobol*^′^* sequence seed and the same 160-point Latin-hypercube PRCC. The configuration is the anti-DEC-205 arm of the NOD module at deterministic parameters, read at Week 30. The three outputs are islet beta-cell mass *B*, the islet ratio *R_I_/E_I_* and the peak pDLN IL-6 index *C_L_*. Sobol*^′^* indices carry sampling error of roughly *±*0.05 on the dominant parameter and more on the small ones.

**Table C.1:** Sobol*^′^* indices, first-order *S*_1_ / total *S_T_* , two-compartment model (model output).

| Parameter | *B* at Week 30 | *R<sub>I</sub>*/*E<sub>I</sub>* at Week 30 | peak IL-6 (*C<sub>L</sub>*) |
|---|---|---|---|
| *α<sub>LNP</sub>* | +0.287 / 0.363 | +0.678 / 0.841 | +0.922 / 0.936 |
| *η<sub>rec</sub>* | +0.001 / 0.018 | +0.022 / 0.065 | +0.033 / 0.053 |
| *ψ* | +0.004 / 0.005 | +0.019 / 0.019 | -0.000 / 0.000 |
| *k<sub>kill</sub>* | +0.504 / 0.560 | +0.012 / 0.031 | +0.002 / 0.001 |
| *k<sub>reg</sub>* | +0.063 / 0.108 | +0.016 / 0.013 | +0.001 / 0.000 |
| *μ<sub>RE</sub>* | +0.005 / 0.021 | +0.055 / 0.220 | -0.000 / 0.000 |
| *s<sub>E</sub>* | -0.006 / 0.009 | -0.005 / 0.033 | +0.000 / 0.000 |
| *r<sub>B</sub>* | -0.001 / 0.001 | +0.001 / 0.000 | +0.000 / 0.000 |

**Table C.2:** Partial rank correlation coefficients, two-compartment model (model output).

| Parameter | *B* at Week 30 | *R<sub>I</sub>*/*E<sub>I</sub>* at Week 30 | peak IL-6 (*C<sub>L</sub>*) |
|---|---|---|---|
| *α<sub>LNP</sub>* | -0.892 | -0.971 | +0.993 |
| *η<sub>rec</sub>* | +0.516 | +0.816 | -0.828 |
| *ψ* | +0.371 | +0.594 | -0.134 |
| *k<sub>kill</sub>* | -0.946 | +0.206 | +0.155 |
| *k<sub>reg</sub>* | +0.719 | -0.085 | -0.097 |
| *μ<sub>RE</sub>* | +0.325 | +0.629 | -0.032 |
| *s<sub>E</sub>* | -0.195 | -0.401 | +0.052 |
| *r<sub>B</sub>* | +0.040 | -0.039 | -0.044 |

Both structures agree that peak IL-6 is set almost entirely by *α_LNP_* (first-order index 0.922 here, 0.920 in Table 3). They differ on what sets beta-cell mass. In the well-mixed model *α_LNP_* carries a first-order index of 0.688 for Week-30 beta-cell mass and *k_kill_* carries 0.062 (Table 3). In the two-compartment model *k_kill_* carries 0.504 and *α_LNP_* carries 0.287. Part of the dominance of carrier adjuvanticity reported for the well-mixed model is therefore a property of the single-pool structure. The conclusion that *α_LNP_* controls the maturation gate is unchanged, because peak IL-6 is unchanged. The mapping from that gate to beta-cell mass depends on the killing rate, which is calibrated only in the human module (Section 3.2) and not in the NOD module used here.

